# A zinc finger decodes RNA mismatch geometry to allosterically gate coronavirus proofreading

**DOI:** 10.64898/2026.12.02.770742

**Authors:** Keerthic Aswin, Swaminathan Thyagarajan, Harsh Agrawal, Aanchal Yadav, Shaivyanand Singh, Ranjeet Maurya, Manisha kochar, Rohan Bhatia, Niyati Jain, Anant Narayan Bhatt, Rajesh Pandey, Vivek T Natarajan

## Abstract

Large RNA viruses overcome the error catastrophe that limits most RNA genomes by encoding a proofreading exonuclease, yet how it selectively recognizes replication mismatches have remained unclear. We show that coronavirus replication fidelity is achieved through an unexpected proofreading mechanism in which NSP14 exonuclease directly senses replication errors independent of the polymerase. This substrate selectivity is governed by Zinc Finger 1 (ZnF1), which preferentially recognizes mismatch-induced distortions in RNA duplex geometry and couples this recognition event to cooperative activation of catalysis. Our findings reveal an unknown regulatory role for zinc fingers as sensors of sequence-independent RNA conformational distortion. Evolutionary domain swaps identify ZnF1 as the structural determinant of proofreading capacity across divergent nidoviruses. Pharmacological disruption of ZnF1 increases viral mutation burden and synergistically enhances remdesivir potency that are excised by NSP14. These findings establish geometry-dependent mismatch sensing by ZnF1 as the mechanistic basis of coronavirus proofreading fidelity and reveal a chemically tractable antiviral vulnerability.

## Main text

RNA-dependent RNA polymerases (RdRps) are inherently error-prone, incorporating one mismatched nucleotide per 10⁴–10⁶ bases copied, generating the mutational diversity that drives viral evolution and immune escape^1,2^. This elevated error rate, however, imposes a fundamental constraint on genome complexity. Eigen’s quasispecies theory predicts that every replicating system operates near an error threshold beyond which mutational load becomes incompatible with genomic integrity. This limit confines most RNA viruses to compact genomes of 10–15 kb^3,4^. Viruses of the order Nidovirales like coronaviruses present a striking exception with genomes spanning 26–40 kb, the largest among known RNA viruses. Members maintain genomic complexity that defies the error threshold predicted for proofreading-deficient replicases^5–7^. This paradox is resolved, in part, by the acquisition of a 3′–5′ exonuclease encoded by non-structural protein 14 (NSP14), which confers proofreading capacity and enables these viruses to sustain unusually large genomes without catastrophic mutational collapse^8–13^.

In DNA-based organisms, genome stability is maintained through multilayered fidelity systems in which replicative polymerases discriminate correct nucleotides during incorporation, intrinsic 3′-5′ exonucleases remove mis-paired termini, and post-replicative mismatch repair corrects residual errors^14–21^. In contrast, Most RNA viruses lack such layered correction and instead tolerate high error rates, while host editing enzymes including APOBEC and ADAR further shape viral mutational landscapes^22,23^. Coronaviruses are unusual encoding the NSP14 exonuclease, the fidelity factor to support their expanded RNA genomes, and may represent the RNA functional analogue of proofreading systems long established in DNA replication. However, it remains unclear whether NSP14 functions as a broadly accessible degradative nuclease or as a regulated quality-control factor that selectively responds to mismatched replication intermediates. Resolving how mismatches are sensed and excised is therefore central to understanding coronavirus genome maintenance.

NSP14 is a bifunctional enzyme comprising an N-terminal exonuclease domain (NSP14 ExoN) and a C-terminal N7-methyltransferase domain^24,25^. NSP14 ExoN contains two zinc finger motifs (ZnF1 and ZnF2), distinguishing it from canonical DEDDh exonucleases that lack such auxiliary elements. Zinc fingers are well-established mediators of sequence/structure specific nucleic acid recognition and can couple substrate binding to enzymatic regulation in diverse biological systems^26–32^. Previous studies have suggested structural stabilization and catalytic support roles for ZnF1 and ZnF2 motifs respectively, although their precise functional contributions remain unresolved^24^. The exonuclease activity requires interaction with the accessory factor NSP10, which stabilizes NSP14 and stimulates its catalytic activity^24,33–38^. Genetic inactivation of NSP14 exonuclease activity in murine hepatitis virus and SARS-CoV increases mutation frequency 15–20-fold, confirming its essential role in replication fidelity *in vivo*^9,10,39^. Despite this established function, the mechanistic details underlying proofreading remains poorly defined.

The proofreading activity of NSP14 poses a direct challenge in treating coronaviral infections in humans with nucleoside analogue antivirals, the primary therapeutic class deployed against RNA viral infections^40^. Remdesivir acts by incorporating into nascent RNA and inducing delayed chain termination, while mutagenic analogues such as molnupiravir introduce errors that overwhelm replication fidelity. NSP14-mediated excision of incorporated analogues reduces their antiviral efficacy, contributing to suboptimal clinical outcomes^33,41–46^. Although strategies to inhibit NSP14 have focused on targeting its catalytic site, the conservation of exonuclease active sites across host and viral enzymes presents challenges for selective inhibition^47–49^. Identifying alternative regulatory mechanisms that govern substrate recognition may therefore provide a strategy to overcome proofreading-mediated antiviral resistance.

Here, we show that NSP14 exonuclease intrinsically discriminates mismatches in double-stranded RNA and preferentially accelerates their excision. Within the viral replication complex *in vitro*, NSP14 selectively removes mismatches while maintaining productive RNA synthesis, establishing it as a mismatch-selective proofreading enzyme rather than a constitutive exonuclease. This selective activity is governed by cooperative, zinc finger dependent regulation maintained by mismatched RNA. Mechanistically, we identify a zinc finger motif that mediates substrate-dependent regulation, coupling mismatch recognition to catalytic function. We further demonstrate that this zinc finger senses mismatches by engaging the locally perturbed backbone. These findings define coronavirus proofreading as a regulated, substrate-selective process and establish a molecular framework for mismatch recognition in large RNA genomes. Consistent with this model, perturbation of zinc finger–mediated regulation increases mutational burden and sensitizes viral replication to nucleoside analogues, revealing a regulatory vulnerability that can be exploited to enhance antiviral efficacy.

## Results

### Proofreading exonuclease intrinsically discriminates mismatched dsRNA and accelerates their excision

To determine whether the coronavirus replication machinery can tolerate mismatches during RNA synthesis, we reconstituted the SARS-CoV2 polymerase complex using recombinant NSP12, NSP7 and NSP8 (Sup Fig S1A). Time-resolved primer extension assays revealed that mismatched primers were extended less efficiently than fully complementary substrates, resulting in a reduced rate of product formation (Fig. 1A, Fig 1C-D, Sup Fig S1C). These observations indicate that the replication complex continues to polymerize despite mismatches, albeit with reduced catalytic efficiency. The delay in extension further indicates that mismatch recognition is initiated by the replication complex, suggesting an intrinsic early discrimination step preceding to exonuclease handoff. Addition of the proofreading NSP14 with its cofactor NSP10 selectively enhanced the rate of product formation for mismatched primer, while having minimal effect on matched primer (Fig. 1B–D, Sup Fig S1B-C). This preferential rescue of polymerization kinetics suggests that the proofreading NSP14 selectively acts on mismatched RNA during synthesis by the replication-proofreading complex.

**Fig 1:**
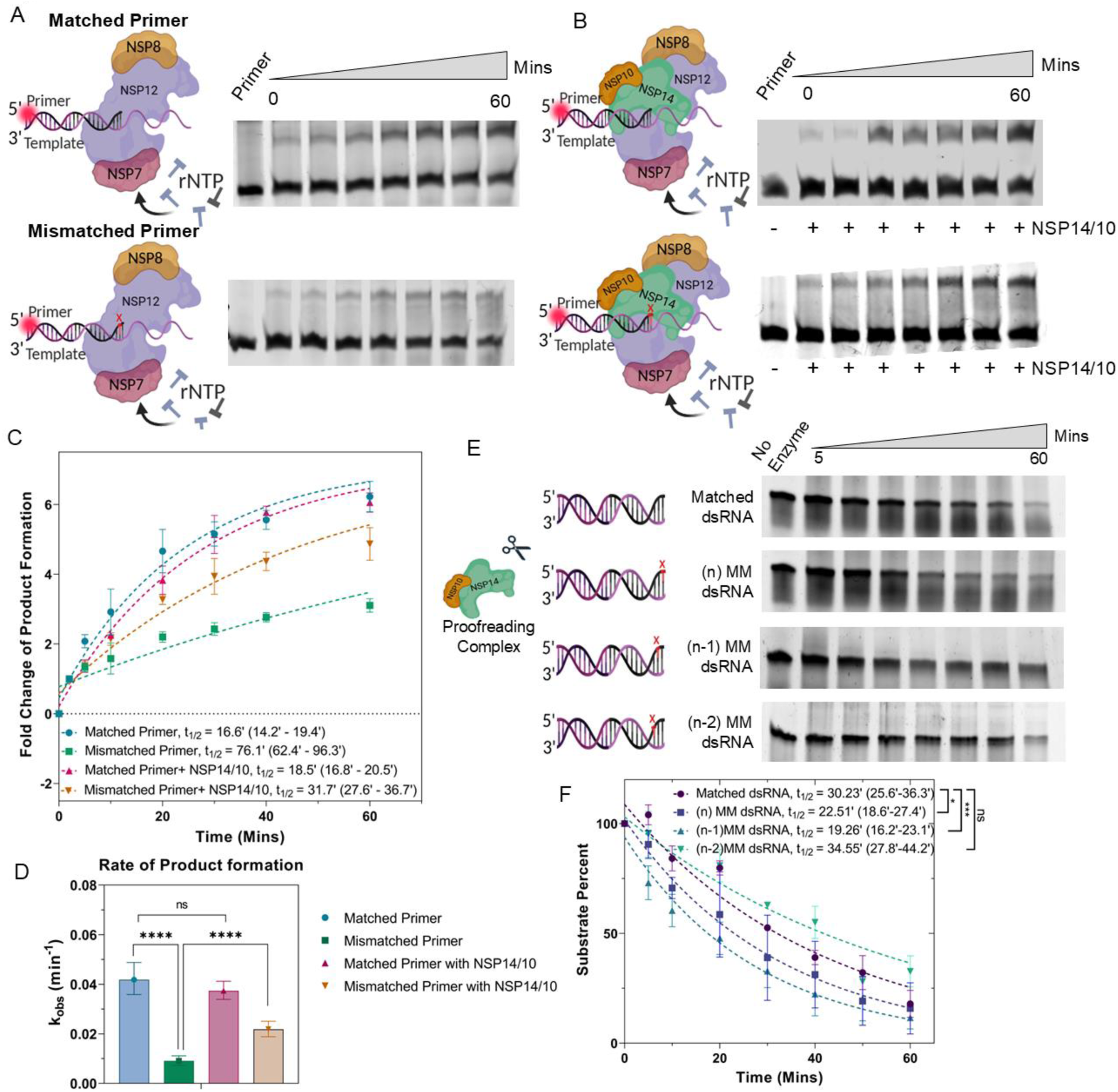
NSP14 exonuclease acts as a proofreading checkpoint with potential to detect and excise mismatches. A. Urea-PAGE gel representing the primer-extension assay in the presence of SARS-CoV2 NSP12/7/8 complex in the ratio 1:3:6. Two assays, one with completely complimentary primer (matched primer), the other with mismatch at (n-1) (mismatched primer) is performed in triplicates. B. Urea-PAGE gel representing the primer-extension assay in the presence of SARS-CoV2 NSP12/7/8 complex in the ratio 1:3:6 and NSP14/10 in ratio 1:3. Two assays, one with completely complimentary primer (Matched primer), the other with mismatch at (n-1) (Mismatched primer) is performed in triplicates. C. The fold change of product formation is depicted by plotting the intensities from the Urea-PAGE gel triplicates for each reaction and fitted using one phase association model. Half time and 95% CI of half time is calculated and mentioned. D. The observed rate constant calculated from intensity fitting is plotted as a bar plots. The statistical significance calculated with Z-test using propagated SE from 95% CI (**** - p < 0.0001). Extra sum-of-squares F-test statistics was significant for matched vs mismatched primer but was not significant for mismatched primer vs mismatched primer with NSP14 (p-value = 0.16). E. Urea-PAGE gel depicting the degradation kinetics of matched and mismatch containing dsRNA till (n-2) over time by NSP14/10 proofreading complex performed in triplicates. F. The rate of substrate degradation is depicted by plotting the intensities from the Urea-PAGE gel and fitted using one phase decay model. Half time and 95% CI of Half time is calculated and mentioned. The statistical significance between Half times of the samples calculated using Z-test based on Standard errors (* - p < 0.05, *** - p < 0.001). Extra sum-of-squares F-test statistics also gave the same statistics for the comparisons.

To understand the mismatch selectivity, we performed time-resolved exonuclease assays using standalone NSP14 with matched and mismatched double-stranded RNA substrates. The half-life of substrate degradation for the matched dsRNA is 30.23 min, this is reduced to 22.51 and 19.26 min for (n) and (n-1) mismatched substrates respectively. However, for (n-2) mismatched dsRNA the half-life of substrate degradation increases to 34.55 min, closer to the match dsRNA. The proofreading NSP14 cleaves mismatches proximal to the 3’ terminal more rapidly than perfect Watson-Crick paired dsRNA (Fig. 1E-F, Sup Fig S1D). This mismatch-position dependence was consistently observed across independent RNA substrates, including AU-rich overhang duplexes, indicating that the effect is not sequence-specific (Sup Fig S1E-F). Together, these results demonstrate that proofreading machinery intrinsically discriminates mismatched dsRNA and preferentially accelerates their excision. Indicating that mismatch sensing and cleavage could be functionally coupled within NSP14.

### NSP14 exhibits cooperative, zinc-dependent regulation consistent with substrate-modulated allosteric behaviour

While these results establish that NSP14 preferentially excises mismatched dsRNA, they do not explain how substrate selectivity is achieved at the enzymatic level. To define the mechanistic basis of mismatch-selective excision, we quantified NSP14 activity using a fluorescence-based exonuclease assay with a quenched mismatched dsRNA substrate (Fig. 2A, Sup Fig S2A). Reaction velocities displayed a sigmoidal dependence on substrate concentration, deviating from classical Michaelis–Menten kinetics (Fig. 2B). Consistent with this, Hill analysis yielded a coefficient of ∼1.6, indicating positive cooperativity in substrate processing, suggesting that NSP14 transitions between distinct activity states rather than functioning as a constitutive exonuclease. To assess whether this behavior reflects multiple RNA-binding interactions, we performed isothermal titration calorimetry using a catalytically inactive NSP14_D90A_ mutant (Fig. 2C, Sup Fig S2B-C). The binding stoichiometry (N ≈ 4) indicates that NSP14 can engage multiple RNA molecules simultaneously, leading to a model in which RNA binding at an allosteric site could modulate enzyme activity. The isolated exonuclease domain retained sigmoidal kinetics with a Hill coefficient (∼1.9), indicating that cooperative regulation is intrinsic to this domain (Fig. 2D, Sup Fig S2D-F).

**Fig 2:**
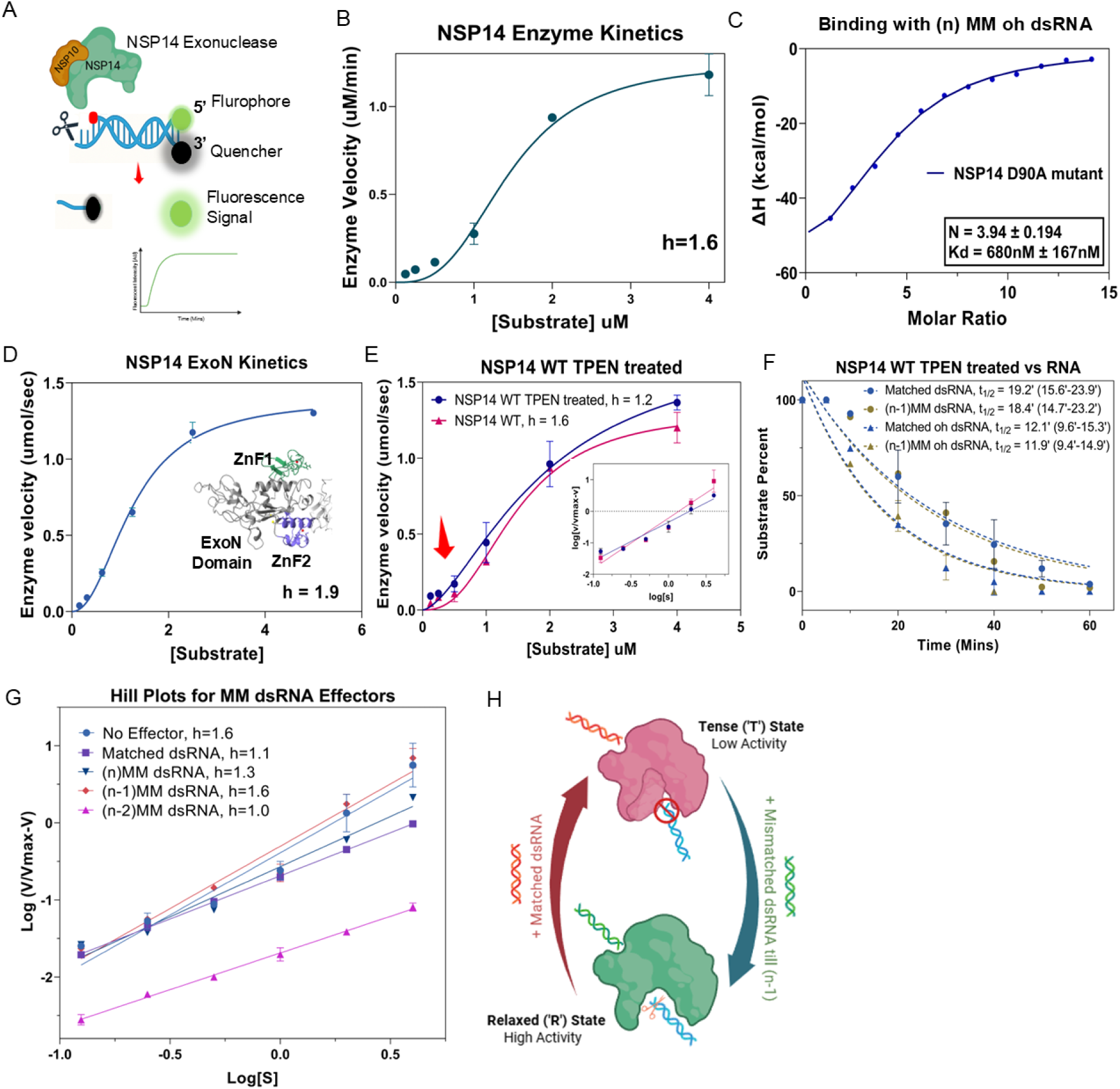
Mismatch containing RNA duplex cooperatively regulates NSP14 activity. A. Schematic of the fluorescence-based exonuclease assay designed to evaluate NSP14 enzyme kinetics. B. Initial velocity versus substrate concentration plot for NSP14 fitted with an allosteric sigmoidal model (Number of replicates, N=3). Hill constant value is mentioned. C. Isothermal calorimetry binding curve for NSP14 active site mutant D90A interaction with mismatch at (n) containing overhang (oh) dsRNA [(n) MM oh dsRNA] used in fluorescence-based exonuclease assay in duplicates. The stoichiometry (N) and Binding constant values (Kd) are represented with standard errors. D. Initial velocity versus substrate concentration plot for NSP14 exonuclease domain fitted with an allosteric sigmoidal model (N=3). Hill constant value is mentioned. Inset depicts NSP14 exonuclease domain with its Zinc fingers. E. Hill plot (log[S] vs log[(V−Vmax)/V]) illustrating the degree of allosteric regulation for NSP14 exonuclease activity, with and without TPEN treatment, fitted using an allosteric sigmoidal model (N=3). The Hill coefficient values are indicated. F. The rate of substrate degradation by TPEN treated NSP14 on matched and (n-1) MM dsRNA, matched and mismatch at (n-1) containing overhang (oh) dsRNA is depicted by plotting the intensities from the Urea-PAGE gel and fitted using one phase decay model (N=2). Half time and 95% CI of Half time is calculated and mentioned. No significant difference is observed. G. Hill plot analysis (log[S] vs log[(V−Vmax)/V]) for reactions using matched and the 3 mismatched dsRNA effectors (N=2). The calculated Hill coefficients indicate the degree of cooperativity exerted by the effectors on the NSP14 enzyme. H. Schematic representation of how the different RNA duplexes regulate NSP14 enzyme activity.

Given the presence of zinc finger motifs within the exonuclease domain, we next examined their contribution to this cooperative behavior. First, to assess whether zinc finger motifs contribute to RNA engagement, we generated recombinant GST fusion ZnF1 and ZnF2 domains. The proteins were eluted as monomers and secondary structure estimation via Circular Dichroism (CD) was performed to evaluate the domain folding (Sup Fig S3A-C). We assessed the ability of the Zinc finger domains to bind RNA substrates using microscale thermophoresis. Both zinc fingers were capable of binding single- and double-stranded RNA, with ZnF2 exhibiting higher overall affinity (Sup Fig S3D-E). These observations establish that NSP14 zinc fingers possess intrinsic RNA-binding capability and may contribute to substrate engagement beyond the catalytic site. Because the zinc finger domains are critical for NSP14 structural stability, mutating these residues results in insoluble protein. In this context, zinc chelation of the purified protein provides a practical approach to evaluate their role. Disruption of zinc fingers using the chelator TPEN markedly altered the kinetic profile, reducing the Hill coefficient toward unity (h ≈ 1.2), consistent with loss of cooperativity (Fig. 2F). These results indicate that intact zinc finger motifs are necessary for cooperative regulation of NSP14 activity.

To determine whether loss of cooperativity affects substrate selectivity, we examined degradation of matched and mismatched dsRNA by zinc chelated NSP14. Disruption of zinc coordination culminates in loss of regulatory control leading to heightened excision of matched dsRNA and results in equivalent cleavage of both matched and mismatched substrates abolishing the mismatch selectivity (Fig. 2F, Sup Fig S3F). This data rules out passive accessibility of destabilized duplex ends as the reason for NSP14 mismatch selectivity, arguing against active-site-driven discrimination. The ability of zinc finger motifs to bind RNA, combined with their requirement for cooperative kinetics indicates that these domains could regulate NSP14 for differential cleavage.

We next tested whether RNA substrates themselves can modulate this cooperativity by performing effector assays in which matched or mismatched dsRNA duplexes were added in trans. In the absence of added effector, NSP14 displayed cooperative kinetics (h ≈ 1.6). Addition of mismatched dsRNA at (n) and (n-1) preserved this cooperativity (h ≈ 1.3–1.5) and maintained high catalytic activity. In contrast, matched dsRNA reduced the Hill coefficient to ∼1 and decreased the maximal reaction velocity (Fig. 2G). Mismatch at (n-2) also displayed loss in cooperativity like matched dsRNA, however the V_max_ was significantly reduced. A similar trend was observed for the AU-rich overhang duplexes (Sup Fig S3F).

These observations indicate that NSP14 activity is not uniformly enhanced by RNA binding but is selectively tuned by the mismatch status. Mismatched dsRNA maintains a cooperative, high-activity state, whereas matched dsRNA fails to induce this activation and favours a lower-activity regime. Disruption of zinc coordination abolishes this mismatch-dependent regulation, yielding a non-selective catalytic state. Together, these findings demonstrate that NSP14 activity is governed by cooperative, zinc finger dependent regulation selectively maintained by mismatched dsRNA substrates (Fig. 2H).

### ZnF1 motif acts as the primary mismatch-sensing module

NSP14 exhibits cooperative, substrate-dependent kinetics suggesting the presence of a regulatory mechanism that couples RNA engagement to catalytic activation. Given that NSP14 contains multiple zinc finger motifs positioned adjacent to the exonuclease active site and bind RNA, we hypothesized that these domains may function as regulatory modules. We therefore investigated the contribution of individual zinc fingers to mismatch recognition.

To identify the molecular determinant of mismatch recognition, we assessed the RNA-binding properties of the NSP14 zinc finger motifs. Microscale thermophoresis revealed that ZnF1 binds mismatched dsRNA with substantially higher affinity than fully matched substrates, with ∼4-fold preference for (n) and (n−1) mismatches compared to matched or more distal mismatches (n−2) (Fig. 3A). In contrast, ZnF2 exhibited comparable binding affinities across all substrates, indicating a lack of mismatch selectivity (Sup Fig S4A). GST alone control showed negligible binding across all substrates (Sup Fig S4B). Disruption of zinc coordination using TPEN abolished this preferential binding by ZnF1, reducing its affinity for mismatched substrates to levels comparable to matched RNA (Fig. 3B). These results demonstrate that ZnF1 selectively recognizes mismatched dsRNA in a zinc-dependent manner.

**Fig 3:**
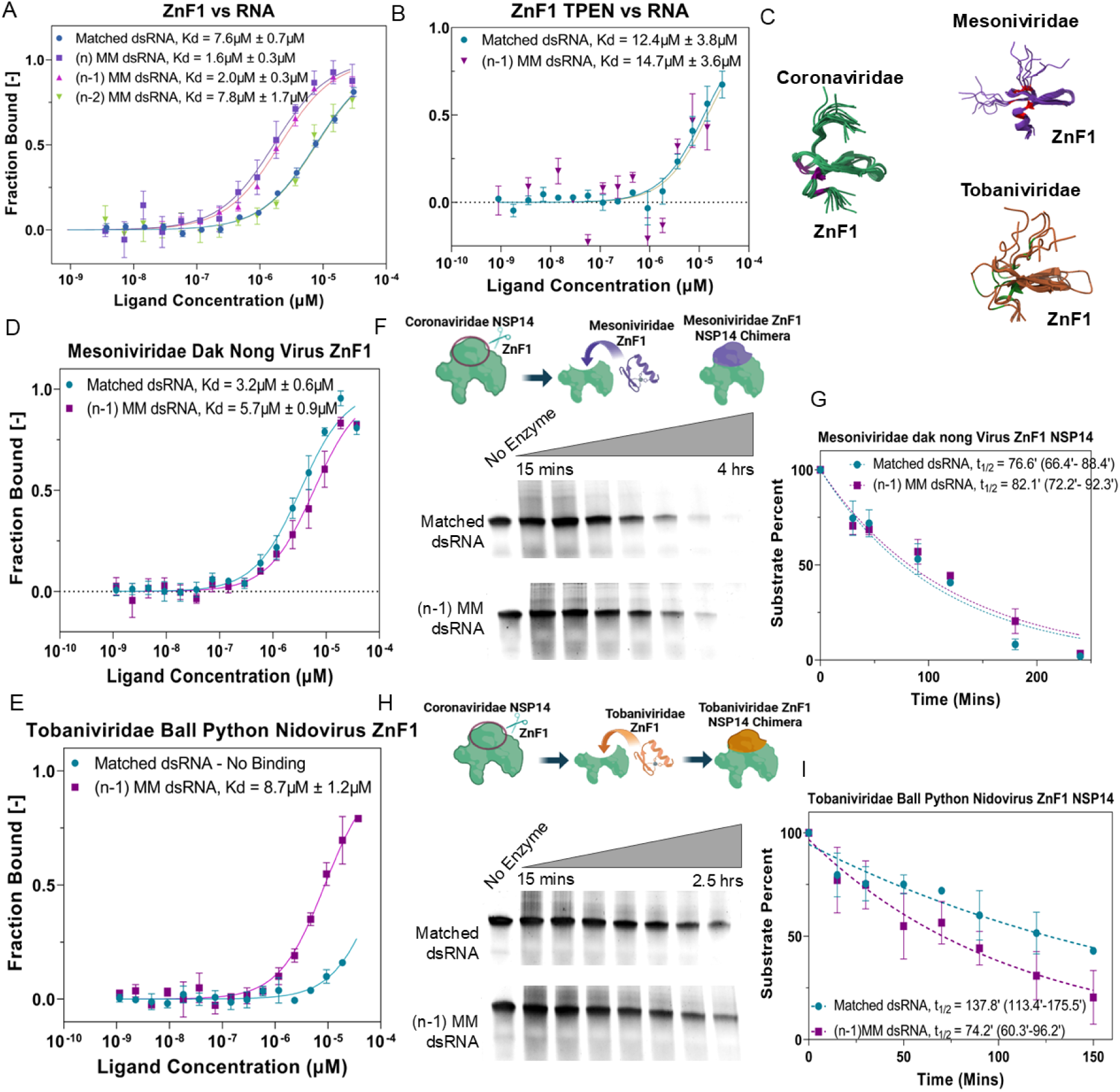
Zinc finger domain ZnF1 couples mismatch sensing to exonuclease activity. A. Microscale Thermophoresis (MST) analysis of recombinant NSP14 Zinc Finger 1 (ZnF1) motif binding to matched and mismatch containing dsRNA till (n-2) (N=4). Dissociation constants (Kd) for each interaction are mentioned with Kd confidence. B. MST analysis of ZnF1 motif binding to matched and (n−1) MM dsRNA following TPEN treatment (N=4). Kd values are provided for each interaction with Kd confidence. C. Modelled orthologues of ZnF1 domains from related families (Mesonivirdae and Tobaniviridae) of coronaviruses. For each of the family, ZnF1 from 10 representative species were modelled and superimposed. D. MST analysis of Mesoniviridae Dak Nong virus ZnF1 motif binding to matched and (n−1) MM dsRNA (N=4). Kd values are provided for each interaction with Kd confidence. E. MST analysis of Tobaniviridae Ball Python Nidovirus ZnF1 motif binding to matched and (n−1) MM dsRNA (N=4). Kd values are provided for each interaction with Kd confidence. F. Schematic of Mesoniviridae Dak Nong virus ZnF1 containing NSP14 chimera. Urea-PAGE gel depicting the degradation kinetics of matched and (n-1) MM dsRNA over time by Mesoniviridae ZnF1 NSP14 chimera protein (N=3). G. The rate of substrate degradation is depicted by plotting the intensities from the Urea-PAGE gel and fitted using one phase decay model. Half time and 95% CI of Half time are calculated and mentioned. No significant difference is observed. H. Schematic of Tobaniviridae Ball Python Nidovirus ZnF1 containing NSP14 chimera. Urea-PAGE gel depicting the degradation kinetics of matched and (n-1) MM dsRNA over time by Tobaniviridae ZnF1 motif containing NSP14 chimera protein (N=3). The statistical significance between Half times of the samples calculated using Z-test based on Standard errors is significant (p < 0.001). I. The rate of substrate degradation is depicted by plotting the intensities from the Urea-PAGE gel and fitted using one phase decay model. Half time and 95% CI of Half time are calculated and mentioned.

To understand whether ZnF1 is a determinant of mismatch-selective proofreading, we leveraged evolutionary divergence across nidoviruses as a natural perturbation of zinc finger architecture. Guided by genome size variation across nidoviruses, we selected Tobaniviridae and Mesoniviridae representing comparable and smaller genomes respectively, to probe potential differences in proofreading capacity (Sup Fig S4C-D). Structural modeling reveals divergence in ZnF1 architecture: despite conservation of the core zinc-coordinating residues, Mesoniviridae adopts a canonical C2H2 fold, whereas Tobaniviridae and Coronaviridae exhibit a modified configuration enriched in flexible loop regions (Fig. 3C, Sup Fig S4E). we purified recombinant proteins of representative ZnF1 from Mesoniviridae and Tobaniviridae to assess their RNA-binding properties (Sup Fig S4F). ZnF1 from Mesoniviridae bound matched and mismatched dsRNA with comparable affinity, indicating a lack of mismatch discrimination (Fig. 3C, Sup Fig S4G). In contrast, Tobaniviridae ZnF1 preferentially bound mismatched dsRNA, similar to the binding selectivity observed for coronaviral ZnF1 (Fig. 3D, Sup Fig S4H).

Further to test if these differences in binding translate into functional consequences, we generated chimeric NSP14 proteins in which the coronaviral ZnF1 was replaced with orthologous motifs. Substitution with Mesoniviridae ZnF1 abolished mismatch-selective excision, whereas replacement with Tobaniviridae ZnF1 preserved preferential cleavage of mismatched substrates (Fig. 3E–G, Sup Fig S4I-J). Replacement with a structurally divergent ZnF1 from Mesoniviridae results in uniformly slow and non-selective cleavage, indicating loss of both mismatch sensing. In contrast, substitution with Tobaniviridae ZnF1 retains preferential excision of mismatched substrates, indicating that mismatch recognition is catalytically coupled to excision. This also demonstrates that mismatch sensing is not an intrinsic property of the exonuclease active site, but is imposed through ZnF1 dependent allosteric regulation. Together, these results demonstrate that ZnF1 is both necessary and sufficient to confer mismatch-selective RNA binding and to enable preferential excision of mismatched substrates by NSP14.

### ZnF1 preferentially engages structurally perturbed RNA duplexes

Having established that the ZnF1 domain enables selective recognition of mismatched dsRNA and that this recognition is coupled to enhanced catalytic activity, we next sought to elucidate the structural basis underlying this proofreading mechanism. In particular, understanding how ZnF1 discriminates between mismatched and fully paired duplex RNA at the molecular level is key to explaining this selectivity. To address this, we combined molecular dynamics simulations with orthogonal biophysical measurements to define the interaction landscape between ZnF1 and RNA substrates. We performed molecular dynamics (MD) simulations of ZnF1 in complex with matched and (n−1) mismatched dsRNA substrates. Given the small size of the ZnF1 domain (∼3 kDa), experimental structure determination was not feasible, and MD simulations were used to explore potential interaction modes. Simulations were performed for both matched and mismatched duplexes using identical sequences as in the biochemical assays, with two independent trajectories of 1 μs each. Both systems remained structurally stable over the course of the simulations as assessed by RMSD analyses, had intact peptide compactness and minor fluctuations at the RNA termini (Sup Fig S5A-E).

Contact residence analysis revealed a marked difference in interaction stability between the two systems. In the matched dsRNA complex, ZnF1 formed transient interactions distributed across multiple RNA residues. In contrast, in the mismatched dsRNA system, ZnF1 established persistent interactions localized around the mismatch site, with several contacts maintained for >80% of the simulation time (Fig. 4B). Notably, the same residues of ZnF1 were involved with both matched and mismatched complexes, highlighting that the mismatch selectivity arises not from distinct binding interfaces but from differences in interaction stability. Energy decomposition analysis identified two arginine residues (Arg212 and Arg213) as major contributors to electrostatic interactions, while a tryptophan residue (Trp227) contributed predominantly through van der Waals interactions (Fig. 4B).

**Fig 4:**
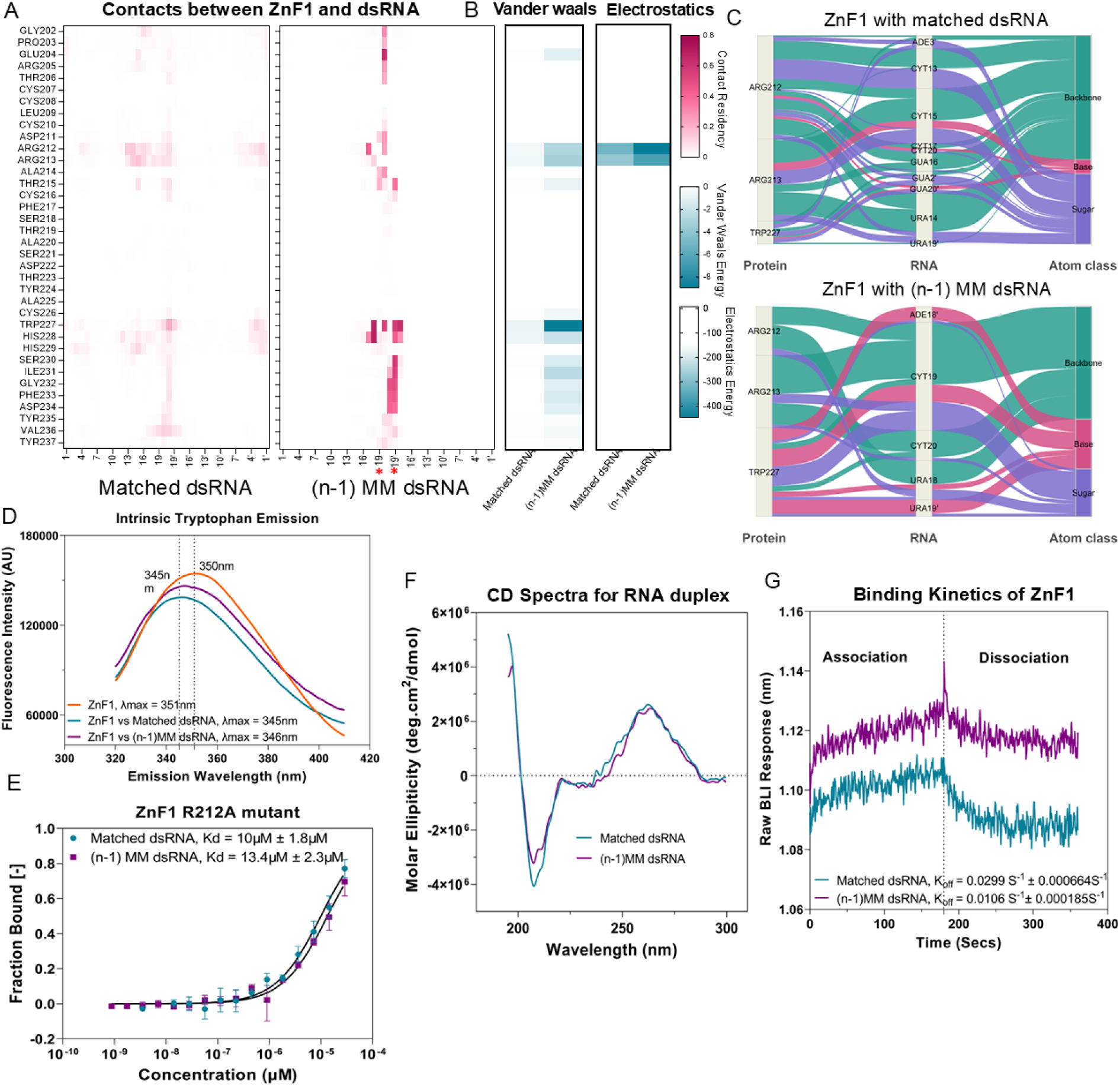
Mismatch sensing by ZnF1 is enabled by engaging the locally frayed backbone of dsRNA with mismatch. A. Heatmap depicting the interaction of every residue in ZnF1 with every residue in the matched and (n-1) MM dsRNA calculated from MD trajectories. The heatmap is colored based on the average residence time of the interaction through the entire simulation times. The residues that carry the mismatch in (n-1) MM dsRNA is highlighted using red asterisk. The data depicted is the average residence time calculated from two 1μs independent trajectories for each system. B. Heatmap depicting the Vander Waals and electrostatics energy contribution by every residue in ZnF1 for interaction with Matched and (n-1) MM dsRNA. The data depicted is the average energy contribution calculated from two 1μs independent trajectories for each system. C. Alluvial plot depicting the key residues (contributing for interactions energy) in ZnF1 interacting with the class of atom in every residue in the matched dsRNA (top) and (n-1) MM dsRNA (bottom). Top 25 percentile interactions based on the residence time is plotted. The data is averaged from the independent trajectories. D. Plot representing the intrinsic tryptophan fluorescence emission spectra for ZnF1, ZnF1 with matched dsRNA, ZnF1 with (n-1) MM dsRNA. The λ_max_ for each of the spectra is mentioned. E. MST analysis of R212A ZnF1 mutant motif binding to matched and (n−1) MM dsRNA (N=4). Kd values are provided for each interaction with Kd confidence. F. Circular Dichroism (CD) spectra of matched and (n-1) MM dsRNA. G. Biolayer inferometry (BLI) response plot depicting the association and dissociation signal curve for ZnF1 interaction with matched and (n-1) MM dsRNA. The dissociation constant (K_off_) extracted by fitting the response curve is mentioned with standard errors.

Analysis of RNA structural parameters revealed that the mismatch induces localized perturbations in duplex geometry, including reduced base-pairing interactions, increased inter-base separation, and enhanced backbone flexibility, without global disruption of helical structure (Sup Fig S5F-H). We observed a localized increase in solvent accessibility of the RNA backbone phosphates surrounding the mismatch site, accompanied by enhanced atom-level contacts within this region, predominantly involving exposed phosphate and sugar moieties (Sup Fig S5I-J). A focused atom-level interaction analysis for the three key residues that show maximal energy contribution revealed that Arg212 and Arg213 primarily engages the phosphate backbone through electrostatic interactions, with additional contacts to base atoms specifically near the mismatch site by Trp227 (Fig. 4C). However, in matched duplexes, interactions were largely restricted to transient backbone contacts with duplex residues by arginine electrostatics. Beyond qualitative differences in how matched and mismatched duplex RNA interact with the key residues Arg212, Arg213, and Trp227, there is a marked difference in residence time, with longer occupancy observed for mismatched RNA (Fig 4A). Dynamic Cross-Correlation Matrix (DCCM) analysis of the simulation trajectories revealed pronounced anti-correlated motions between the zinc-coordinating structural core and the RNA-interacting interface of ZnF1 specifically in the presence of the mismatch-containing (n−1) MM dsRNA (Sup Fig S6A-B). These observations suggest that the zinc-binding core dynamically regulates the conformational state of the RNA-binding interface. Consistently, simulations performed in the absence of the coordinated zinc ion resulted in a substantial loss of stable interactions between ZnF1 and the mismatch-containing dsRNA (Sup Fig S6C-E). Notably, this phenomenon was captured earlier experimentally in our MST assays, where TPEN-mediated zinc chelation markedly impaired the RNA-binding capability of ZnF1 (Fig 3B). These findings indicate that zinc coordination is essential for maintaining the conformational coupling required for stable engagement of (n-1) MM dsRNA by ZnF1.

Taken together, these analyses suggest that mismatch selectivity by ZnF1 arises not from recognition of a distinct structural feature, but from preferential stabilization of interactions with locally perturbed RNA duplexes. Based on this, we propose a model in which ZnF1 exhibits similar initial engagement with both matched and mismatched RNA, but differ in the stability of binding, with mismatched nucleotides supporting more persistent interactions.

To validate this model, we next employed complementary biophysical approaches to directly measure RNA binding and interaction kinetics. We first monitored intrinsic tryptophan fluorescence of ZnF1 upon RNA binding. Binding to both matched and mismatched dsRNA resulted in a modest blue shift (∼5 nm) in emission maxima, indicating a change in the local environment of Trp227 (Fig. 4D), consistent with its involvement in RNA interaction. We mutated key arginine residue (R212A) in ZnF1 domain and assessed the binding ability with dsRNA. We observed that the ZnF1 R212A mutant lost the mismatch specific binding and exhibited significantly lower binding affinity for both matched and (n-1) MM dsRNA (Fig 4E). Circular dichroism (CD) analysis of RNA duplexes revealed that the mismatched dsRNA exhibits reduced ellipticity at A_210_ nm compared to the matched duplex, consistent with local perturbation of helical structure (Fig. 4F), in agreement with MD-derived structural features. To assess interaction kinetics, we performed biolayer interferometry (BLI). ZnF1 exhibited a ∼3-fold higher dissociation rate (k_off_) for matched dsRNA compared to mismatched dsRNA, indicating that interactions with matched duplexes are more transient (Fig. 4G).

Together, these results indicate that ZnF1 does not recognize mismatches through a distinct binding interface but instead preferentially stabilizes interactions with structurally perturbed RNA duplexes. This differential interaction stability provides a mechanistic basis for mismatch-selective engagement by ZnF1.

### Pharmacological perturbation of ZnF1 disrupts substrate discrimination and increases mutational burden

Building on the identification of ZnF1 as the determinant of mismatch-selective proofreading, we next asked whether perturbation of this module could alter substrate discrimination and impact replication fidelity. To identify compounds capable of modulating NSP14 function, we performed virtual screening of FDA-approved molecules targeting both the catalytic site and the ZnF1 region (Sup Fig S7A-B). From the top-ranked candidates, a focused set was selected for experimental validation using a fluorescence-based exonuclease assay. Two compounds, Pyrvinium and Zinc Undecylenate (ZU), inhibited NSP14 activity, with ZU exhibiting stronger inhibition (∼70%) compared to Pyrvinium (∼40%) (Fig. 5A). Dose–response analysis yielded IC₅₀ values of 6.1 μM for ZU and 62.3 μM for Pyrvinium (Fig 5B, Sup Fig S7C).

**Fig 5:**
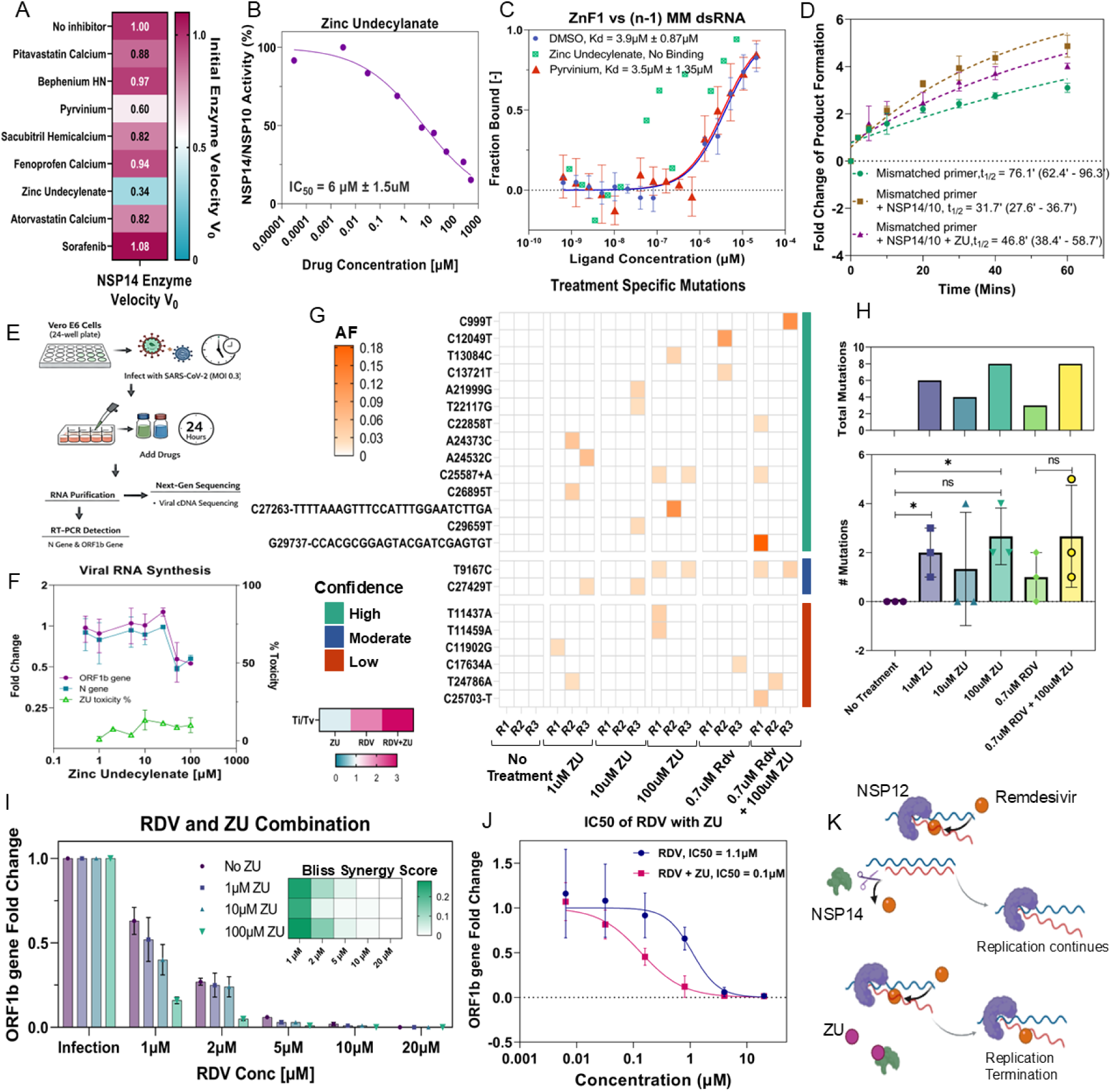
Disrupting allosteric ZnF1 inhibits NSP14, impairs proofreading enhancing mutation accumulation and remdesivir potency. A. Heatmap showing the Initial Enzyme velocity (V_0_) of NSP14 exonuclease in the presence of various drug treatments, measured using fluorescence-based exonuclease assay. B. Dose–response curves for Zinc Undecylenate (ZU), with IC₅₀ value with SE derived from three-parameter non-linear regression model. C. MST analysis of the ZnF1 motif of NSP14 following treatment with vehicle control, Pyrvinium, or Zinc Undecylenate against (n–1) MM dsRNA (N=3). Binding affinities (Kd) are provided with Kd confidence. D. The fold change of product formation is depicted for each of the condition by plotting the intensities from the Urea-PAGE gel triplicates for each reaction and fitted using one phase association model. Half time and 95% CI of Half time is calculated and mentioned E. Schematic representation of the experimental protocol of SARS-CoV2 viral infection in Vero E6 cells and drug treatment conditions followed by downstream experiments. F. Plot depicting the viral RNA synthesis with Zinc Undecylenate treatment by measuring the RNA levels of two genes ORF1b and N-gene of SARS-CoV2 using qRT-PCR. The cytotoxicity on the host cell without infection is represented in the right Y-axis. G. Heatmap highlighting the mutations with their allele frequency detected in the viruses upon No treatment and dose dependent treatment of ZU, Remdesivir (RDV) and RDV with ZU after 24 hours. The confidence levels for each mutation are represented. Ti/Tv ratio for the all the mutations detected for every specific drug treatment is represented as a heatmap. H. Bar plots representing the number of mutations per every replicate for every sample group. The statistical significance calculated using student’s T-test and represented. The total number of mutations across every sample group is represented as a bar plot at the top. I. Bar plots representing the ORF1b gene fold change when treated with multiple doses of RDV and ZU drug combination during SARS-CoV2 infection. Bliss synergy score was calculated and plotted as heatmap as inset for the combinations. J. IC_50_ curves for RDV in the presence and absence of ZU. K. Schematic representation of observed ZU role in RDV potentiation.

To determine whether these compounds differentially affect mismatch recognition, we assessed ZnF1–RNA interactions using microscale thermophoresis. ZU abolished the binding of ZnF1 to mismatched dsRNA, whereas Pyrvinium retained mismatch-selective binding comparable to control conditions (Fig. 5C). These results indicate that while Pyrvinium likely functions at catalytic site, ZU perturbs RNA binding to ZnF1. We further evaluated the effect of ZU on NSP14 within the replication–proofreading complex by introducing ZU into the primer-extension assay containing a mismatched primer. We observed that ZU significantly reduced the NSP14-mediated rescue of product formation (Fig 5D, Sup Fig S7F-G). In contrast, addition of ZU to the replication complex containing a matched primer did not alter the rate of product formation, indicating that ZU specifically impairs the mismatch-dependent RNA processing activity of NSP14 (Sup Fig S7D-E,G).

To assess the functional consequences of ZnF1 perturbation in a cellular context, we performed SARS-CoV2 infection assays in Vero E6 cells followed by drug treatment. ZU alone produced a moderate reduction in viral RNA levels at very high concentration (∼40% at 100 μM) with limited cytotoxicity to the host cells (∼10%), indicating limited antiviral activity under these conditions (Fig. 5E). We next examined the impact of ZnF1 perturbation by ZU on viral mutational dynamics. Deep sequencing of viral RNA following dose-dependent ZU treatment revealed an increase in low-frequency mutations with increasing drug concentrations (Fig. 5F–G). The mutations were identified through a stringent multi-step filtering pipeline designed to minimize sequencing and amplification artifacts, including thresholds for adequate sequencing depth and statistical assessment of strand bias^50^, thereby ensuring that only variants with confidence representing true mutation signals were retained for downstream analysis (Sup Fig S8A-D). In a single-cycle infection model, untreated virus showed no detectable variants with confidence, whereas drug-treated samples consistently exhibited low-frequency mutations supported by high sequencing depth and bidirectional strand reads. Given the limited replication window of SARS-CoV-2 under these conditions, these variants likely represent early stochastic replication errors. Notably, ZU treatment altered the mutation spectrum by increasing transversion events, consistent with a selective loss of geometry-based proofreading that normally suppress structurally disruptive replication errors (Fig. 5G, Sup Fig S8E).

Given the role of NSP14 in counteracting nucleoside analogues, we tested whether ZnF1 perturbation alters sensitivity to remdesivir (RDV). Combination treatment with ZU and RDV resulted in enhanced suppression of viral RNA levels compared to either of the treatment alone, with positive Bliss synergy scores (Fig. 5H, Sup Fig S9A). Consistent with this synergism, the IC₅₀ of RDV decreased by approximately 10-fold in the presence of 100 μM ZU (Fig. 5I). Together, these findings demonstrate that pharmacological disruption of ZnF1 impairs substrate discrimination, increases mutational burden, and enhances sensitivity to nucleoside analogue antiviral therapeutic.

Collectively, our findings define NSP14 proofreading as a substrate-selective process governed by ZnF1-mediated recognition of structurally perturbed RNA. Through biochemical, biophysical, pharmacological and evolution-guided perturbations, we establish ZnF1 as the central determinant that couples mismatch engagement to exonuclease activity. Disruption of this coupling compromises substrate discrimination, increases mutational burden, and sensitizes viral replication to nucleoside analogues. These results provide a mechanistic framework for how large RNA viruses maintain replication fidelity while retaining adaptability and identify ZnF1 as a regulatory node that can be exploited to modulate antiviral responses.

## Discussion

Coronaviruses encode the largest known RNA genomes yet maintain replication fidelity far exceeding the error rates of RNA polymerases alone. The NSP14 exonuclease has long been implicated in maintaining this replication fidelity, but how the replication complex selectively corrects errors without degrading the overwhelming majority of correctly synthesized RNA has been unknown. We demonstrate that the NSP14 exonuclease functions within the replication machinery as a tightly regulated, mismatch-specific nuclease that enables selective error correction without impeding productive RNA synthesis. The ZnF1 zinc finger module of NSP14 acts as a substrate quality sensor that gates catalytic activation upon detection of aberrantly base-paired substrates. This architecture resolves a fundamental paradox of how an RNA virus achieves selective proofreading without imposing prohibitive kinetic costs on genome replication.

NSP14 preferentially accelerates excision of mismatched duplexes compared to correctly paired substrates. A selectivity that is mechanistically essential, since a constitutively active exonuclease would degrade nascent strands regardless of error status, severely compromising replication throughput. ZnF1-dependent activation thus couples error correction specifically to structurally aberrant RNA, allowing faithful elongation to proceed unimpeded, establishing proofreading as an active surveillance mechanism. NSP14 functions as a quality control checkpoint embedded within the replication machinery, analogous in principle to exonuclease proofreading in high-fidelity DNA polymerases but adapted to the distinct geometric demands of RNA synthesis.

Unlike B-form DNA, RNA adopts A-form geometry with compact backbone packing, altered groove dimensions, and inherent structural plasticity, making discrimination of replication errors from permissible structural variation a non-trivial recognition problem. Our data indicate that ZnF1 solves this by sensing perturbations in duplex architecture generated by defective base pairing rather than nucleotide identity per se, a geometry-based surveillance strategy. Through its specific role in NSP14, ZnF1 exemplifies an emerging principle in which zinc-coordinating modules serve as regulatory inputs that couple substrate sensing to catalytic output. Cooperative kinetic behaviour dependent on intact zinc coordination and its disruption upon perturbation of the ZnF1 fold is consistent with allosteric communication between the sensing surface and the exonuclease active site. The detailed conformational pathway remains to be defined at atomic resolution, but the functional evidence positions ZnF1 as the decision-making element that transforms NSP14 from a passive degradative enzyme into a responsive, substrate-gated proofreader.

Chimeric exchange of ZnF1 domains across nidovirus families provides evolutionary context for the emergence of proofreading selectivity. The inability of Mesoniviridae zinc fingers to effectively discriminate mismatched nucleotides, in contrast to the selective mismatch recognition observed in coronaviruses, points to a potential mechanistic role for zinc finger diversification for replication fidelity. This pattern is consistent with Eigen’s error threshold wherein as genome size expands, incremental improvements in copying fidelity confer substantial fitness advantages. Thus, in the absence of efficient mismatch recognition, Mesoniviridae likely operate with reduced replication fidelity, potentially constraining their genomes to an intermediate size. Remodelling of ZnF1 may therefore represent a modular evolutionary solution that enhanced proofreading selectivity without requiring redesign of the ancestral exonuclease catalytic core.

Nucleoside analogues such as remdesivir exhibit less efficacy because of NSP14-mediated excision of incorporated chain terminators. While existing inhibitory strategies targeting the catalytic site face selectivity challenges due to DEDDh family enzymes conservation in the host, our results identify substrate discrimination as an orthogonal vulnerability. Pharmacologic disruption of ZnF1 uncouples mismatch sensing from selective proofreading, elevates mutational burden, and synergizes with remdesivir. Targeting proofreading control rather than catalysis itself can therefore both sensitize viruses to chain-terminating analogues and drive populations toward error catastrophe, a strategy warranting further pursuit with selective ZnF1-targeting molecules as effective therapeutics.

More broadly, this work establishes that RNA virus replication fidelity can be governed by dedicated sensory modules separable from catalytic machinery. For coronaviruses, which must balance genomic stability against adaptive mutability across an exceptionally large genome, ZnF1-mediated surveillance offers a mechanistic solution to this tension and a regulatory logic that may extend to other large-genome RNA pathogens whose fidelity mechanisms remain poorly understood.

## Methods

### Protein expression and purification

For expression of the proteins, the vectors were transformed into Rosetta competent *E. coli* cells. Expression cultures were grown in LB containing 50 µg/ml kanamycin/carbenicillin to an OD_600_ of 0.5 and expression was induced with 0.25 mM IPTG at 16°C. Additionally 50µM Zinc sulphate (ZnSo4) was added in the LB broth while expression. After overnight incubation, cells were collected, flash-frozen and stored at −80°C. All proteins were purified at 4°C.

The proteins 14His-SUMO-nsp7, 14His-SUMO-nsp8, and 14His-SUMO-nsp12 were purified by Ni-NTA affinity, proteolysis by His-Ulp1, removal of cleaved 14His-SUMO and His-Ulp1 by Ni-NTA, desalting and size exclusion chromatography. E. coli pellets containing these proteins were resuspended in lysis buffer (50 mM Tris–HCl pH 7.5, 500 mM NaCl, 10% glycerol, 1 mM beta mercapto-ethanol, 0.05% Triton-X, 30 mM imidazole) containing protease inhibitors and were lysed by sonication. The lysate was cleared by centrifugation at 20000 g, 60 min, 4°C and the supernatant was incubated with Ni-NTA Agarose to bind the protein for 30 minutes. After incubation, the supernatant with beads were incubated overnight with SUMO-specific protease His-Ulp1 at a concentration of 0.02 mg/ml. The beads were loaded into a column and then washed with washing buffer (50 mM Tris–HCl pH 7.5, 500 mM NaCl, 10% glycerol, 30 mM imidazole) and protein was eluted with elution buffer (50 mM Tris–HCl pH 7.5, 300 mM NaCl, 10% glycerol, 1 mM beta mercapto-ethanol, 400 mM imidazole). For the GST-tagged proteins (NSP14-GST, NSP10-GST, ZnF1-GST, ZnF2-GST and GST), the proteins were affinity purified using glutathione, desalting and size exclusion chromatography. E. coli pellets containing these proteins were resuspended in lysis buffer (50 mM Tris–HCl pH 7.5, 500 mM NaCl, 10% glycerol, 1 mM beta mercapto-ethanol, 0.05% Triton-X, 30 mM imidazole) containing protease inhibitors and were lysed by sonication. The lysate was cleared by centrifugation at 20000 g, 60 min, 4°C and the supernatant was incubated with glutathione beads to bind the protein for 30 minutes. The beads were loaded into a column and then washed with washing buffer (50 mM Tris–HCl pH 7.5, 500 mM NaCl, 10% glycerol, 30 mM imidazole) and protein was eluted with elution buffer (50 mM Tris–HCl pH 7.5, 300 mM NaCl, 10% glycerol, 1 mM beta mercapto-ethanol, 40 mM reduced glutathione). For the treatment of proteins with TPEN, the proteins were affinity purified, then incubated with TPEN at 100µM for 30 mins in 4°C. The proteins were desalted using desalting column and the proteins were further purified by gel filtration using a Superdex 200 pg 10/200 column (GE Healthcare). The proteins were concentrated, flash-frozen and stored at −70°C.

### Primer-extension assay

The template strand and the Cy5 primer were annealed at 1 : 2 ratio (10 µM : 20 µM respectively) by heating the oligonucleotide mix to 75°C for 5 min and gradually cooling it down to 4°C over 50 min in annealing buffer (10 mM Tris–HCl pH 8.0, 1 mM EDTA, 20 mM NaCl and 5 mM MgCl_2_). First, the protein-RNA complex was initiated by incubating RNA substrate in substrate buffer (10 mM Tris–HCl pH 8.0, 1 mM EDTA, 20 mM NaCl and 5 mM MgCl_2_) containing the RdRp complex (NSP12/7/8 in the ratio 1:3:6, concentration-400µM:1200µM:2400µM) at 30°C for 15 minutes. Then, the complex was added to the reaction buffer (20 mM HEPES pH 7.5, 10 mM KCl, 1 mM DTT, 5 mM MgCl_2_, 2 mM MnCl_2_) containing 1mM rNTPs and the polymerization reaction was performed at 30°C. The reaction was stopped by adding 5 µl stopping buffer (100 mM EDTA, 0.5% SDS, 10 mg/ml proteinase K) and incubating at 55°C for 30 mins. After treatment, the reactions were denatured using 2x formamide solution (100% Formamide) for 5 minutes heating at 95°C and the products were then analysed by running on a 20% denaturing UREA PAGE gel in 1× TBE buffer for 50 min at room temperature and 200 V. In reactions with proofreading machinery, NSP14/10 in the ratio 1:3 (concentration- 200µM:600µM) was added to the RdRp complex and the reactions were performed as explained above. Typhoon FLA was used to image Cy5 fluorescence. The band intensities in the gels were quantified using ImageJ software and plotted in graphpad prism, fitted with one phase association exponential curve to estimate half-life and rates of product formation. 95% Confidence intervals are reported and the statistical significance were estimated Z-test using propagated SE from 95% CI. And each replicate was individually plotted and values estimated to calculate Extra sum-of-squares F-test.

### In vitro exonuclease gel assay

The single stranded RNAs were annealed at 1:1 ratio to form respective dsRNAs by heating the oligonucleotide mix to 95°C for 5 min and gradually cooling it down to 4°C over 50 min in annealing buffer (10 mM Tris–HCl pH 8.0, 1 mM EDTA, 20 mM NaCl and 5 mM MgCl_2_) using PCR. The exonuclease assays were performed by incubating the dsRNA with NSP14/10 in the ratio 1:3 (concentration- 200µM:600µM) in the reaction buffer (50 mM TRIS-HCl pH 7.5, 2 mM MgCl2, 2 mM DTT) at 37°C. After reactions, the reactions were stopped using 2x gel loading buffer II solution (invitrogen) and denatured for 5 minutes heating at 95°C and the products were then analysed by running on a 20% denaturing UREA PAGE gel in 1× TBE buffer for 50 min at room temperature and 200 V. The gels were stained with SYBR Gold stain (Invitrogen) for 30 minutes and washed and imaged using SYBR Gold filter in Biorad imaging system. The band intensities in the gels were quantified using ImageJ software and plotted in graphpad prism, fitted with one phase dissociation exponential curve to estimate half-life and rates of substrate degradation. 95% Confidence intervals are reported and the statistical significance were estimated Z-test using propagated SE from 95% CI. And each replicate was individually plotted and values estimated to calculate Extra sum-of-squares F-test.

### Fluorescence based exonuclease assay

To prepare the dsRNA substrate, Fluro-Quench dsRNA (one 17-nt ssRNA with 6FAM fluorophore and other smaller 13-nt ssRNA with BHQ1 quencher at 5’ends), RNA oligos were annealed at a final concentration of 50 μM. To anneal, samples were heated in a PCR cycler to 95 °C for 5 min and then cooled to 5 °C in 5 °C increments over 18 cycles of 1 min each. Exonuclease activity assays were performed at 37 °C in black bottom 96 well plates. The reactions were performed in the following buffer: 50 mM TRIS-HCl pH 7.5, 2 mM MgCl2, 2 mM DTT. NSP14 and NSP10 were used at 200 nM and 600 nM, respectively, maintaining a molar ratio of 1:3, while the dsRNA substrate was added at a final concentration of 1 μM. The fluorescence intensity of each well was measured every 150 s on an Infinite 200 microplate reader (Tecan) over the course of the activity assay using the following settings: Excitation 490 nm (±9 nm)/Emission 520 nm (±20 nm).

### Microscale Thermophoresis

MST binding experiments were conducted using the Monolith NT.115 instrument (Nanotemper Technologies) in an MST buffer consisting of 20 mM Tris-HCl (pH 7.5), 150 mM NaCl, 0.05 % Tween, and 1 mM DTT, 2mM ZnCl2. A concentration of 25-30μM protein was used for all assays. A range of RNA concentrations, from 70 nM to 1.1 pM, were prepared through serial dilutions and incubated with the protein for 15–20 min at room temperature. The samples were then loaded into capillaries, and measurements were taken using a nano-red detector. Data were collected in 4-6 replicates, and the resulting binding curves were analyzed and fitted using the MO. Affinity Analysis software (Nanotemper Technologies) to determine the binding affinities and error rates and reported after evaluation of signal to noise ratio and chi-squared values.

### Docking and Molecular Dynamics simulations

The matched and (n-1) MM dsRNA were modelled with the same sequences used in the assays using Chimera. ZnF1 motif from SARS-CoV2 NSP14 structure (#PDB 9FZK) was extracted. Two dockings, one for ZnF1 with matched dsRNA and the other ZnF1 with (n-1) MM dsRNA was performed using HADDOCK webserver^51^. The best bound complexes based on the binding energies were used as the starting conformation for Molecular Dynamics Simulation. Charmm-GUI^52^ was used to build the inputs for simulation with solvation utilising the TIP3P water model inside a cubic box. The Zinc coordinating residues were given the correct protonation states for interaction with Zinc ion. Using the typical minimization and equilibration methods, all the systems were brought into equilibrium. All the systems were simulated using GROMACS and the CHARMM all-atom force field. Real space cut-off distance was chosen at 1.2 nm and periodic boundary conditions were applied. To determine the forces and potential between grid points, a fourth-order cubic interpolation was utilised in conjunction with a particle mesh Ewald (PME) summation with a grid spacing of 0.16 nm. One nanometer was chosen as the van der Waals cutoff. The equations of motion were numerically integrated with a 2fs time step, and the coordinates were stored every 100ps. The steepest descent approach of energy minimization was used to the initial systems. A modified Berendsen thermostat Tcoupling bath was used to maintain 310K temperature and a Parrinello-Rahman barostat was utilised for pressure coupling at 1 bar. The production run was for 1 μs and done in duplicates for each of the simulations.

Analysis of Trajectories: The global analysis of trajectories was carried out by computing Root Mean Square Deviation (RMSD) using GROMACS modules rms, Root mean square fluctuations using rmsf. The number of hydrogen bonds was identified using hbond module. The binding energy of the RNA with protein was calculated using g_mmpbsa package. MDanalysis python package was used to calculate the interaction between RNA and peptide. VMD was used for visualization and generation of molecular images. High quality images were generated using python and GIMP (GNU image manipulation program) v2.10.

### Viral Infection studies on Vero-E6 cell line

Vero E6 (African green monkey) cells were cultured and maintained in Eagle’s Minimum Essential Medium (MEM; Sigma-Aldrich) with 10% heat-inactivated fetal bovine serum (HIS-FBS) (FBS; Sigma-Aldrich) and 10 mM HEPES buffer. Media was fortified with penicillin, streptomycin, and nystatin to prevent microbial contamination. Culture was incubated at 37℃ and 5% *CO*_2_ in incubator and routinely monitored for morphology and confluency before used for further experiments.

### Viral Infection and PCR Based Analysis

Vero E6 cells were seeded in 24-well plates at a density of 7.5 X 10^4^ cells/well. After 24 hours, cells were infected with SARS-CoV-2 at a multiplicity of infection (MOI) of 0.3 for 1 hour. Post-adsorption, cells were washed and replenished with complete MEM and drugs were added. At 24 hours post-infection, culture supernatants were collected for extracellular viral RNA extraction, while intracellular RNA was isolated using TRIzol™ Reagent. Viral RNA from both fractions was purified using the PureLink™ Viral RNA/DNA Mini Kit following the manufacturer’s instructions. Quantification of viral genomic RNA targeting the structural (N gene) and non-structural (ORF1b gene) regions was performed using the CoviPath™ COVID-19 RT-PCR Kit (Thermo Fisher Scientific) on a CFX96 Touch Real-Time PCR Detection System (Bio-Rad). Then the fold change values are plotted in graphpad prism and fitted with three-parameter non-linear regression function to estimate IC_50_ values. For Synergy calculation between two drugs ZU and RDV, synergism was evaluated using the Bliss independence model. Fold change values were converted to fractional inhibition (E = 1 − FC). The expected combined effect was calculated as *E_Bliss_* = *E_A_* + *E_B_* − (*E_A_* ⋅ *E_B_*). Synergy scores were defined as ΔE = *E_observed_* − *E_Bliss_*, where positive values indicate synergistic interactions.

## Acknowledgements

We acknowledge Dr. Yasmeen Khan and Dr. Talat Azam from CSIR-Institute of Genomics and Integrative Biology for training in MST, ITC and CD experiments. We acknowledge the use of ChatGPT (OpenAI – GPT 5.5) and Claude AI (Sonnet 4.6) for assistance with language editing and refinement of the manuscript.

## Author Contribution

KA and VTN were involved in the Conceptualization. KA was involved in the Data curation. KA, ST, HA, AY, SS, RM, RB, MK were involved in the Formal analysis. VTN Funding acquisition. KA, ANB, RP, NY and VTN were involved in the Investigation. KA, ST, HA, AY, SS, RM, RB, MK were involved in the Methodology. VTN was involved in the Project administration. VTN was involved in the Resources. KA and RM were involved in the Software. VTN was involved in the Supervision. KA, ST, HA, AY, SS, RM, RB, MK were involved in the Validation. KA Visualization. KA and VTN were involved in the Writing – original draft. KA and VTN were involved in the Writing – review & editing. HA and ANB were involved in the viral infection experiments and performed at INMAS. AY, SS and RM under supervision of RP were involved in SARS-CoV2 genome sequencing and analysis.

## Supplementary Information

Supplementary Materials and Methods

References

## Extended Data File

Tables S1

**Sup Fig S1.**
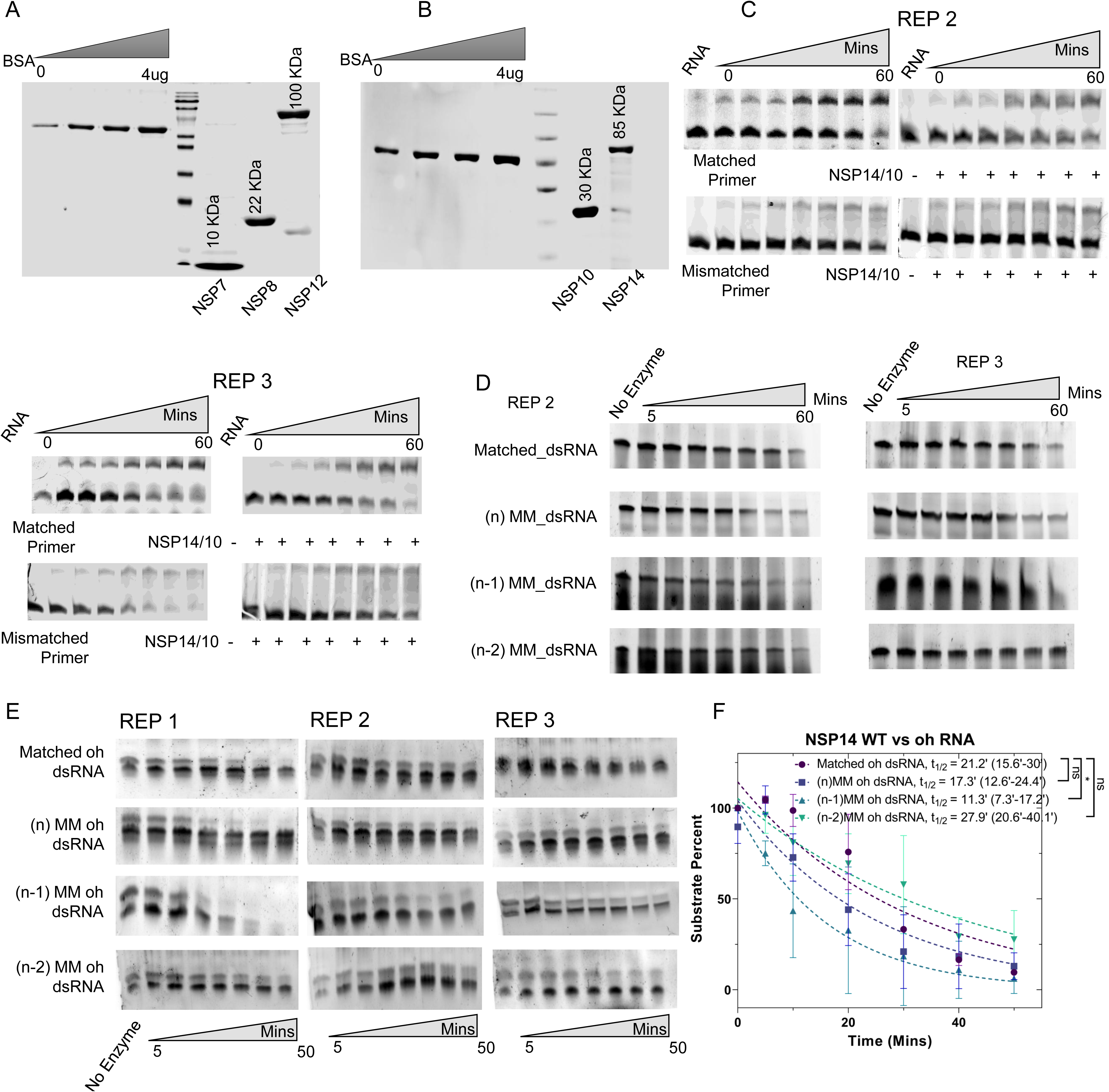

**Sup Fig S2.**
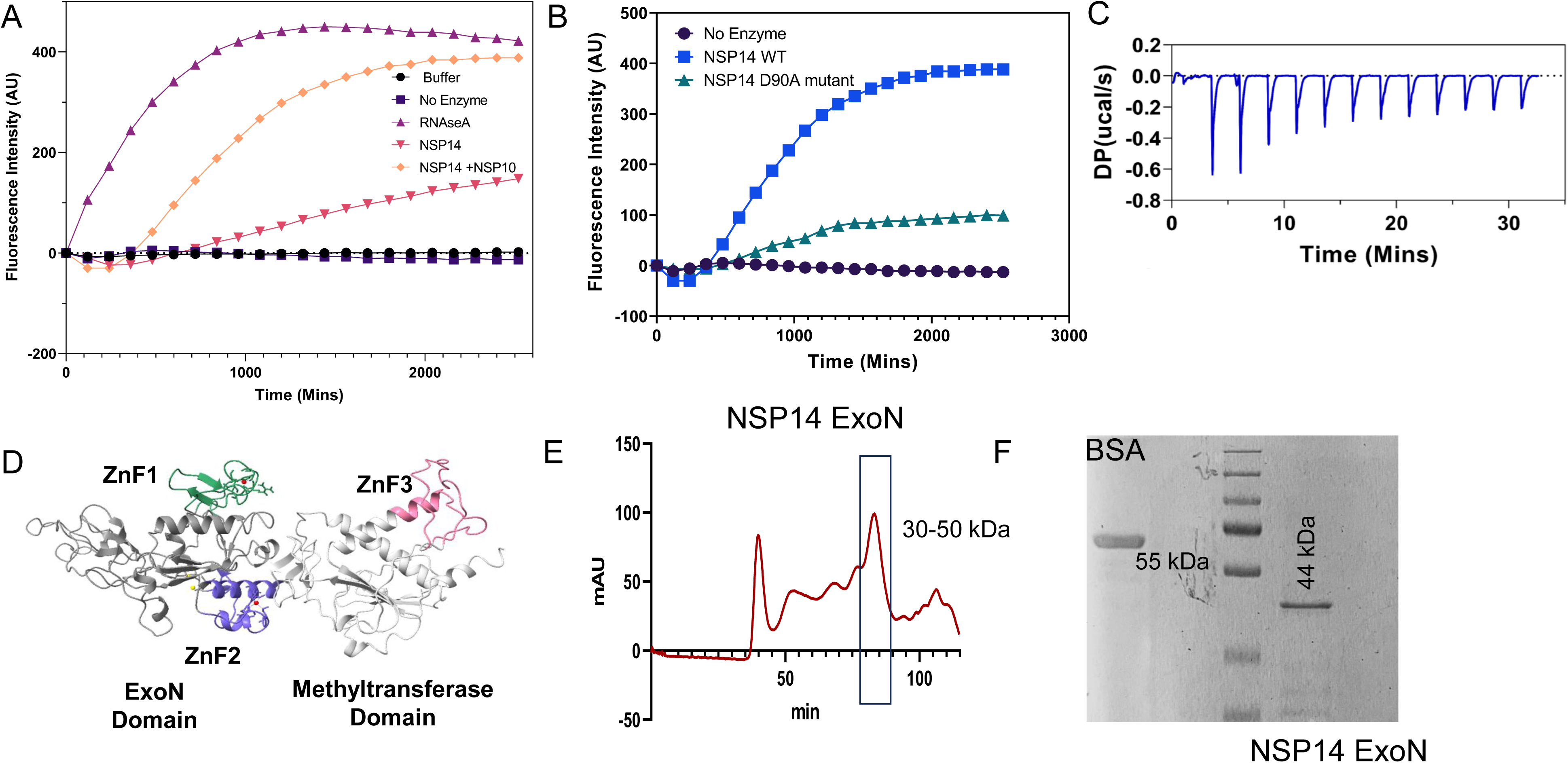

**Sup Fig S3.**
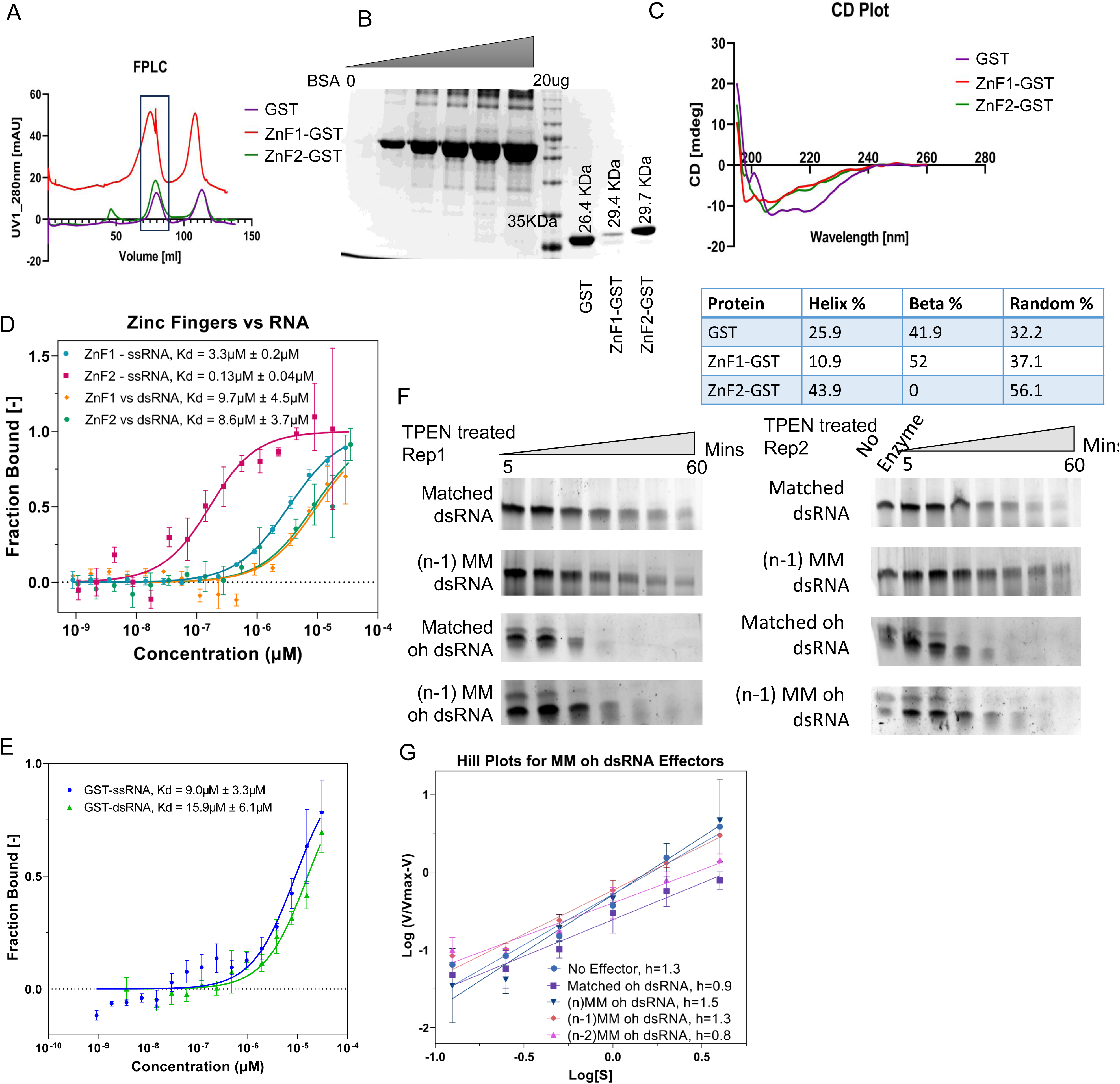

**Sup Fig S4.**
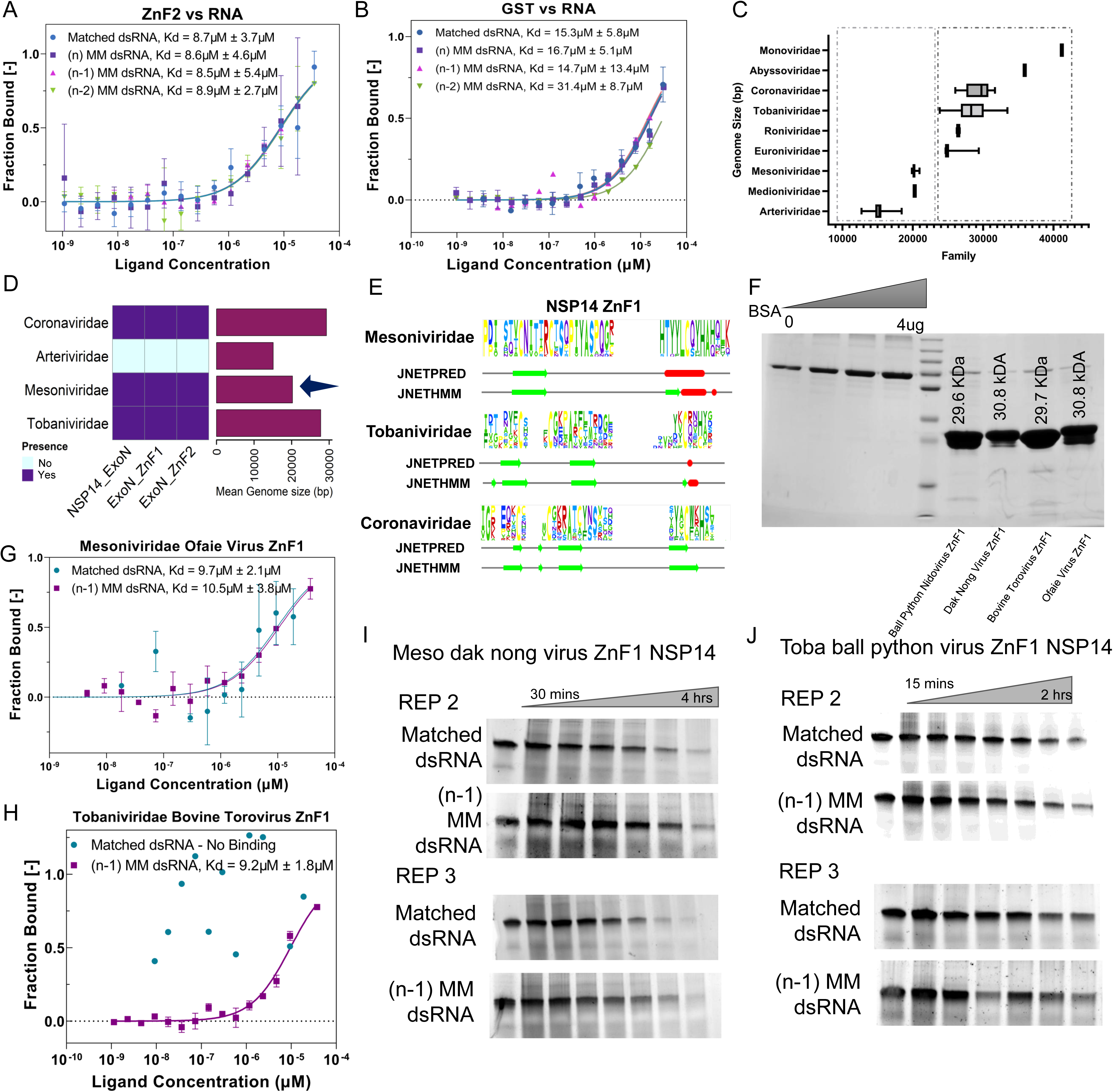

**Sup Fig S5.**
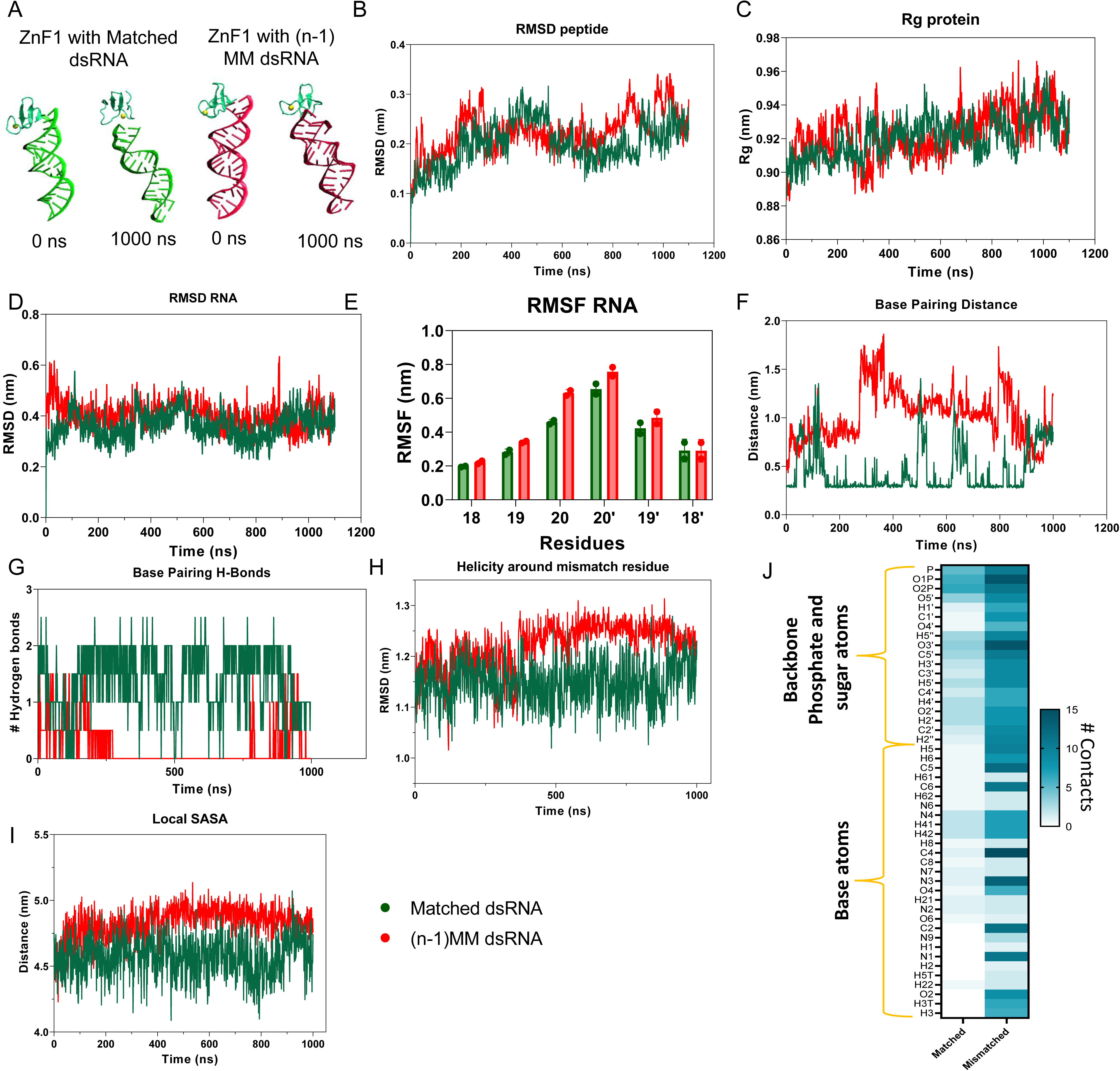

**Sup Fig S6.**
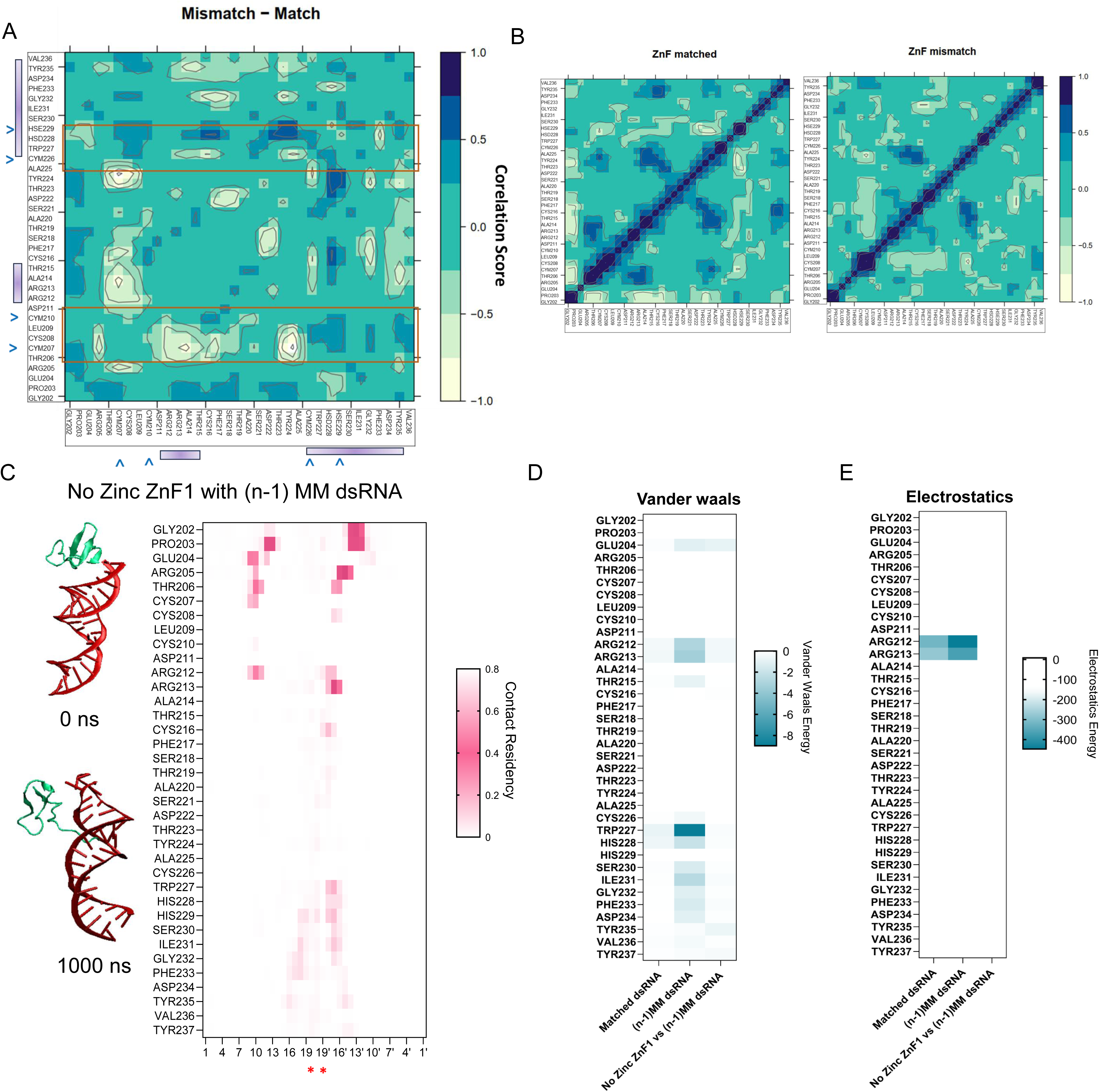

**Sup Fig S7.**
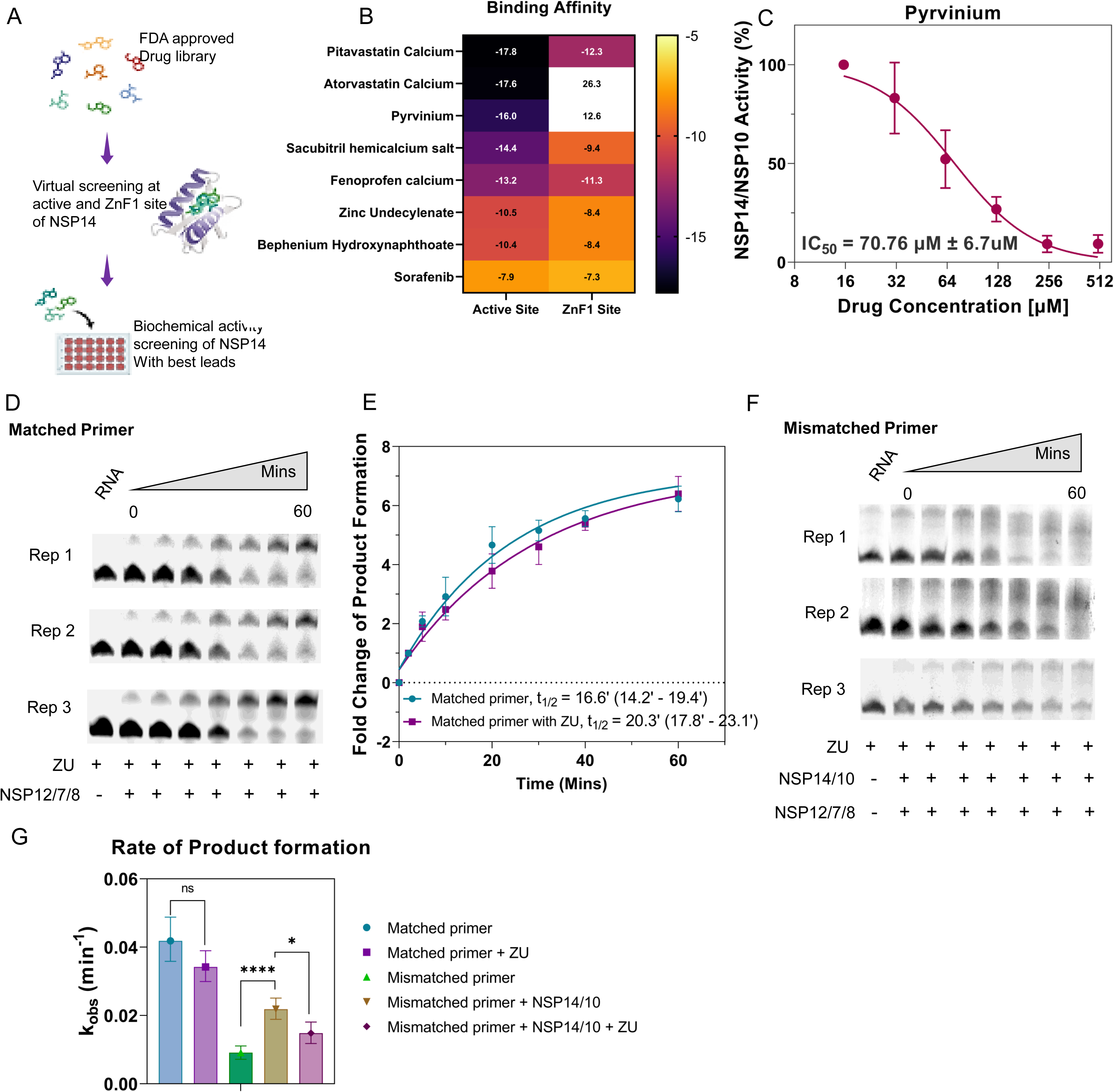

**Sup Fig S8.**
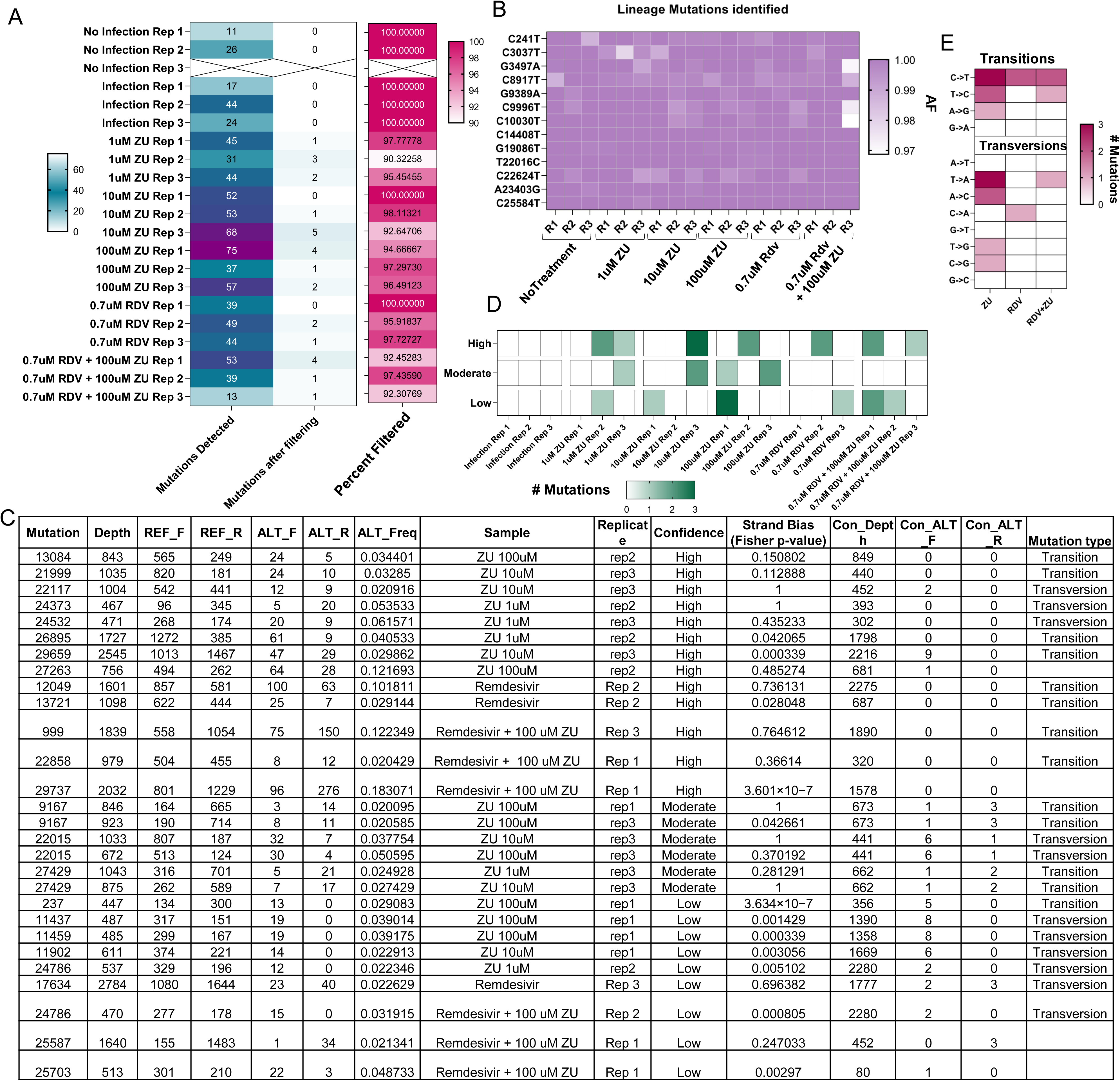

**Sup Fig S9.**
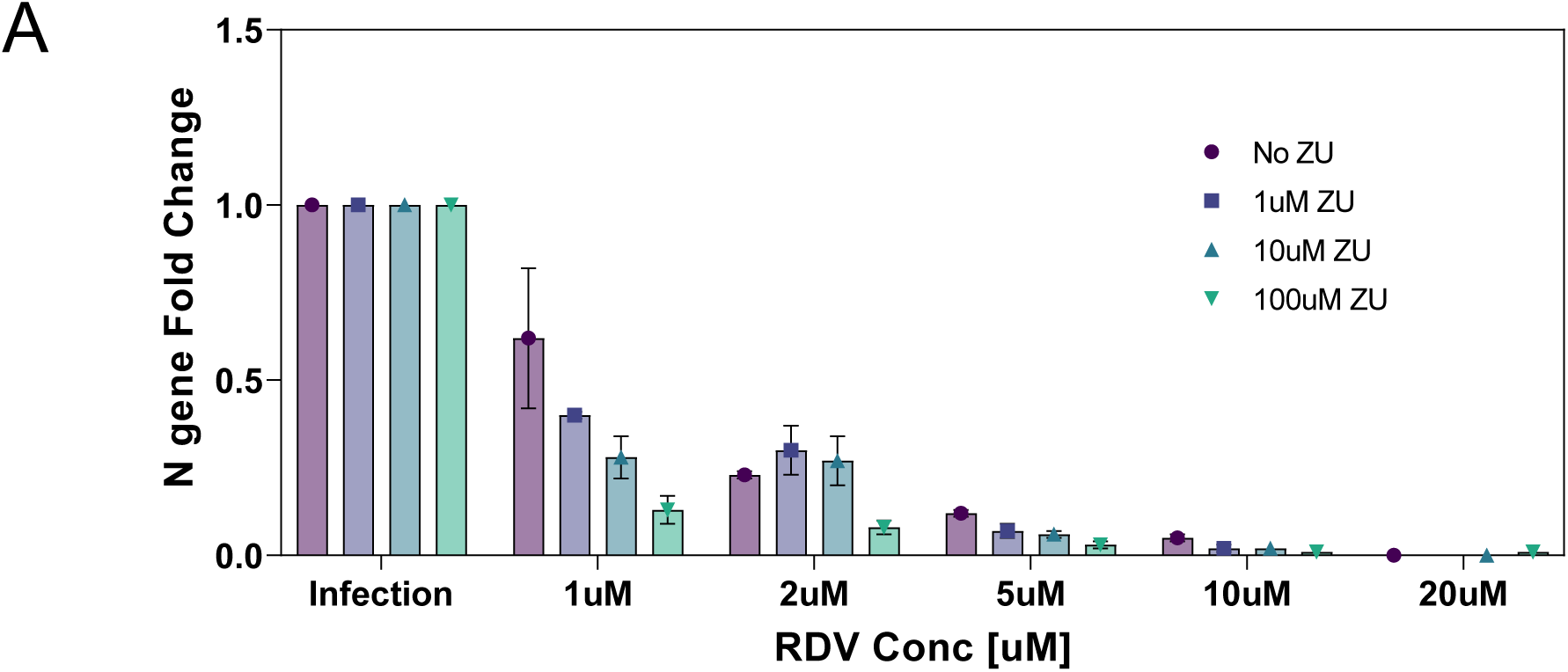

## References

1. Drake, J. W. & Holland, J. J. Mutation rates among RNA viruses. Proceedings of the National Academy of Sciences 96, 13910–13913 (1999).

2. Sanjuán, R. From molecular genetics to phylodynamics: evolutionary relevance of mutation rates across viruses. PLoS pathogens 8, e1002685 (2012).

3. Eigen, M. Selforganization of matter and the evolution of biological macromolecules. Naturwissenschaften 58, 465–523 (1971).

4. Domingo, E. & Holland, J. RNA virus mutations and fitness for survival. Annual review of microbiology 51, 151–178 (1997).

5. Gorbalenya, A. E. Genomics and evolution of the Nidovirales. Nidoviruses 15–28 (2007).

6. Firth, A. E. & Brierley, I. Non-canonical translation in RNA viruses. Journal of General Virology 93, 1385–1409 (2012).

7. Lauber, C., et al. The footprint of genome architecture in the largest genome expansion in RNA viruses. PLoS pathogens 9, e1003500 (2013).

8. Denison, M. R., Graham, R. L., Donaldson, E. F., Eckerle, L. D. & Baric, R. S. Coronaviruses: an RNA proofreading machine regulates replication fidelity and diversity. RNA biology 8, 270–279 (2011).

9. Eckerle, L. D., et al. Infidelity of SARS-CoV Nsp14-exonuclease mutant virus replication is revealed by complete genome sequencing. PLoS pathogens 6, e1000896 (2010).

10. Ogando, N. S., et al. The enzymatic activity of the nsp14 exoribonuclease is critical for replication of MERS-CoV and SARS-CoV-2. Journal of virology 94, 10–1128 (2020).

11. Bouvet, M., et al. RNA 3’-end mismatch excision by the severe acute respiratory syndrome coronavirus nonstructural protein nsp10/nsp14 exoribonuclease complex. Proceedings of the National Academy of Sciences 109, 9372–9377 (2012).

12. Minskaia, E., et al. Discovery of an RNA virus 3′→ 5′ exoribonuclease that is critically involved in coronavirus RNA synthesis. Proceedings of the National Academy of Sciences 103, 5108–5113 (2006).

13. Ogando, N. S., et al. The curious case of the nidovirus exoribonuclease: its role in RNA synthesis and replication fidelity. Frontiers in microbiology 10, 1813 (2019).

14. Schaaper, R. M. Base selection, proofreading, and mismatch repair during DNA replication in Escherichia coli. Journal of Biological Chemistry 268, 23762–23765 (1993).

15. Kunkel, T. A. DNA replication fidelity. Journal of Biological Chemistry 279, 16895–16898 (2004).

16. Albertson, T. M. & Preston, B. D. DNA replication fidelity: proofreading in trans. Current biology 16, R209–R211 (2006).

17. Beckman, R. A. & Loeb, L. A. Multi-stage proofreading in DNA replication. Quarterly reviews of biophysics 26, 225–331 (1993).

18. Buchel, G., et al. Structural basis for DNA proofreading. Nature Communications 14, 8501 (2023).

19. Abbotts, J. & Loeb, L. A. DNA polymerase α and models for proofreading. Nucleic acids research 13, 261–274 (1985).

20. Bebenek, K., Matsuda, T., Masutani, C., Hanaoka, F. & Kunkel, T. A. Proofreading of DNA polymerase η-dependent replication errors. Journal of Biological Chemistry 276, 2317–2320 (2001).

21. Hamdan, S., Carr, P. D., Brown, S. E., Ollis, D. L. & Dixon, N. E. Structural basis for proofreading during replication of the Escherichia coli chromosome. Structure 10, 535–546 (2002).

22. Kim, K., et al. The roles of APOBEC-mediated RNA editing in SARS-CoV-2 mutations, replication and fitness. Scientific reports 12, 14972 (2022).

23. Ratcliff, J. & Simmonds, P. The roles of nucleic acid editing in adaptation of zoonotic viruses to humans. Current opinion in virology 60, 101326 (2023).

24. Ma, Y., et al. Structural basis and functional analysis of the SARS coronavirus nsp14–nsp10 complex. Proceedings of the National Academy of Sciences 112, 9436–9441 (2015).

25. Ogando, N. S., et al. Structure–function analysis of the nsp14 N7–guanine methyltransferase reveals an essential role in Betacoronavirus replication. Proceedings of the National Academy of Sciences 118, e2108709118 (2021).

26. Tao, Z., Gao, P., Hoffman, D. W. & Liu, H. Domain C of human poly (ADP-ribose) polymerase-1 is important for enzyme activity and contains a novel zinc-ribbon motif. Biochemistry 47, 5804–5813 (2008).

27. Clemens, K. R., et al. Molecular basis for specific recognition of both RNA and DNA by a zinc finger protein. Science 260, 530–533 (1993).

28. Luo, X., et al. Molecular mechanism of RNA recognition by zinc-finger antiviral protein. Cell reports 30, 46–52 (2020).

29. Sasai, N., Nakao, M. & Defossez, P.-A. Sequence-specific recognition of methylated DNA by human zinc-finger proteins. Nucleic acids research 38, 5015–5022 (2010).

30. Klug, A. The discovery of zinc fingers and their applications in gene regulation and genome manipulation. Annual review of biochemistry 79, 213–231 (2010).

31. Bird, A. J., et al. Zinc fingers can act as Zn2+ sensors to regulate transcriptional activation domain function. The EMBO journal 22, 5137–5146 (2003).

32. Aoki, S. & Kimura, E. Zinc− nucleic acid interaction. Chemical reviews 104, 769–788 (2004).

33. Ferron, F., et al. Structural and molecular basis of mismatch correction and ribavirin excision from coronavirus RNA. Proceedings of the National Academy of Sciences 115, E162–E171 (2018).

34. Liu, C., et al. Structural basis of mismatch recognition by a SARS-CoV-2 proofreading enzyme. Science 373, 1142–1146 (2021).

35. Grimes, S. L., et al. The coronavirus nsp14 exoribonuclease interface with the cofactor nsp10 is essential for efficient virus replication and enzymatic activity. Journal of Virology 99, e01708–24 (2025).

36. Smith, E. C., et al. Mutations in coronavirus nonstructural protein 10 decrease virus replication fidelity. Journal of Virology 89, 6418–6426 (2015).

37. Baddock, H. T., et al. Characterization of the SARS-CoV-2 ExoN (nsp14ExoN–nsp10) complex: implications for its role in viral genome stability and inhibitor identification. Nucleic acids research 50, 1484–1500 (2022).

38. Bouvet, M., et al. Coronavirus Nsp10, a critical co-factor for activation of multiple replicative enzymes. Journal of Biological Chemistry 289, 25783–25796 (2014).

39. Takada, K., et al. Genomic diversity of SARS-CoV-2 can be accelerated by mutations in the nsp14 gene. Iscience 26, (2023).

40. Robson, F., et al. Coronavirus RNA proofreading: molecular basis and therapeutic targeting. Molecular cell 79, 710–727 (2020).

41. Agostini, M. L., et al. Coronavirus susceptibility to the antiviral remdesivir (GS-5734) is mediated by the viral polymerase and the proofreading exoribonuclease. MBio 9, 10–1128 (2018).

42. Kabinger, F., et al. Mechanism of molnupiravir-induced SARS-CoV-2 mutagenesis. Nature structural & molecular biology 28, 740–746 (2021).

43. Beigel, J. H., et al. Remdesivir for the treatment of Covid-19. New England Journal of Medicine 383, 1813–1826 (2020).

44. Gordon, C. J., et al. Remdesivir is a direct-acting antiviral that inhibits RNA-dependent RNA polymerase from severe acute respiratory syndrome coronavirus 2 with high potency. Journal of Biological Chemistry 295, 6785–6797 (2020).

45. Chen, T., et al. Synergistic inhibition of SARS-CoV-2 replication using disulfiram/ebselen and remdesivir. ACS pharmacology & translational science 4, 898–907 (2021).

46. Shannon, A., et al. Remdesivir and SARS-CoV-2: Structural requirements at both nsp12 RdRp and nsp14 Exonuclease active-sites. Antiviral research 178, 104793 (2020).

47. Smith, E. C., Blanc, H., Vignuzzi, M. & Denison, M. R. Coronaviruses lacking exoribonuclease activity are susceptible to lethal mutagenesis: evidence for proofreading and potential therapeutics. PLoS pathogens 9, e1003565 (2013).

48. Chen, J., et al. Development of pan-anti-SARS-CoV-2 agents through allosteric inhibition of nsp14/nsp10 complex. ACS Infectious Diseases 10, 858–869 (2023).

49. Rona, G., et al. The NSP14/NSP10 RNA repair complex as a Pan-coronavirus therapeutic target. Cell Death & Differentiation 29, 285–292 (2022).

50. Aswin, K. & Natarajan, V. T. Detection of Low-Frequency Mutations (Quasispecies Diversity) in RNA Viral Genome Sequencing Data. protocols.io 10.17504/protocols.io.n92ld4e18l5b/v1 (2026) 10.17504/protocols.io.n92ld4e18l5b/v1.

51. De Vries, S. J., Van Dijk, M. & Bonvin, A. M. The HADDOCK web server for data-driven biomolecular docking. Nature protocols 5, 883–897 (2010).

52. Jo, S., Kim, T., Iyer, V. G. & Im, W. CHARMM-GUI: a web-based graphical user interface for CHARMM. Journal of computational chemistry 29, 1859–1865 (2008).

53. Van Der Spoel, D., et al. GROMACS: fast, flexible, and free. Journal of computational chemistry 26, 1701–1718 (2005).

