## Supplementray Materials for "A zinc finger decodes RNA mismatch geometry to allosterically gate coronavirus proofreading"

**Classification:** Molecular biology, Chemical biology, Enzymology, Translational research

**Running Title:** Evolution of mismatch-selective proofreading across Nidovirales

**Key words:** Coronavirus, NSP14, RNA proofreading, Allosteric regulation, Mismatch recognition, Zinc finger, Replication fidelity, Antiviral resistance, Remdesivir

**Supplementary Materials and Methods:**

***Plasmid constructs***

SARS-CoV2 NSP12, NSP7, NSP8 bacterial expression constructs were obtained from addgene. pK27Sumo_His-SUMO-nsp12 (Addgene plasmid #169188), pK27Sumo_His-SUMO-nsp8 (Addgene plasmid #169187), pK27Sumo_His-SUMO-nsp7 (Addgene plasmid # 169186) was a gift from John Diffley. SARS-CoV2 NSP14 and NSP10 were cloned into PGEX-4T1 construct by amplifying the gene regions from pLXV-EF1alpha-2xStrep-SARS-CoV-2-nsp14-IRES-Puro (Addgene plasmid #141380), pLVX-EF1alpha-SARS-CoV-2-nsp10-2xStrep-IRES-Puro (Addgene plasmid #141376) a gift from Nevan Krogan. ZnF1 and ZnF2 regions from NSP14 amplified from Addgene plasmid #141380 were cloned into PGEX-4T1 construct as a GST fusion protein.

***Enzyme kinetics experiments***

Enzyme kinetics was performed using the fluorescence assay setup explained above. Briefly, the dsRNA substrate was serially diluted 1:2 ratio starting from 4μM and then incubated along with NSP14/10 in the reaction buffer and the fluorescence intensity readings were taken in tecan. For effector reactions, the different dsRNA with match and mismatches were added to the reaction at 10μM concentration in the above experimental setup. The initial velocities for the enzyme for every substrate concentration were identified by calculating the slope between 6^th^ and 9^th^ min of the reaction to ensure the velocities are captured earlier to the dsRNA effectors half-time of degradation, plotted in graphpad prism and fitted with allosteric model to extract V_max_ followed by plotting hill plots to extract hill coefficients.

***Isothermal Calorimetry***

Calorimetric titrations were carried out at 25 °C using Microcal PEAQ-ITC (MicroCal, LLC). D90A mutation was created in NSP14 and purified with the protocol mentioned above. Over the course of 19 injections of 2 μL each, 5μM of dsRNA substrate (Fluro-Quench dsRNA) was titrated into 300 μL of protein at 5μM. The experiments were performed in duplicates. The protein was titrated into the buffer to check that the heat of dilution was not altering our titration results, and an almost negligible heat was detected. The Microcal PEAQ ITC analysis software was used to fit the integrated heat data from titration using the fitted offset option, which automatically subtracts the control heat from the titration.

***Sequence analysis and structural modelling***

The genome sequences and genome sizes for representative viruses from different families in Nidovirales were extracted from NCBI. The presence of NSP14 exonuclease, the ZnF1 and ZnF2 motifs were identified from NCBI annotations and multiple sequence alignments using MAFFT(*51*). Secondary structure predictions from the sequences were done using JNETPRED and JNETHMM(*52*). The NSP14 ZnF1 motif structures and full NSP14 exonuclease structures for 10 representative Mesoniviridae and Tobaniviridae family viruses were predicted using Alphafold webserver and superimposed in chimera visualization software(*53*, *54*).

***Chimeric protein generation***

Two representatives from Mesoniviridae and Tobaniviridae were chosen randomly. The NSP14 ZnF1 motifs from these representatives were identified by sequence comparisons with Coronavirus NSP14 ZnF1 motifs. The sequences were synthesized and cloned into PGEX-4T1 vector to produce recombinant GST fusion proteins. To create Coronaviral NSP14 chimeras with ZnF1 motifs replaced with Mesoniviridae or Tobaniviridae counterparts, restriction sites were carefully introduced in the loop regions of coronaviral NSP14 construct. The ZnF1 orthologues were subcloned into coronaviral NSP14 construct using those restriction sites. All of these proteins are expressed and purified as explained before in the protein purification section.

***Intrinsic Tryptophan emission***

Intrinsic tryptophan fluorescence spectroscopy was used to monitor binding of matched and (n-1) MM dsRNA to the ZnF1 peptide which contains a single tryptophan residue. Measurements were performed using a spectrofluorometer using a 1 cm pathlength quartz cuvette. The peptide was prepared in assay buffer consisting of 20 mM HEPES (pH 7.4), 100 mM NaCl, and 1 mM DTT. For binding measurements, the peptide was diluted to a final concentration of 5 µM in assay buffer and dsRNA concentration also was kept at 5 µM. Tryptophan fluorescence was excited at 295 nm to selectively excite tryptophan residues while minimizing tyrosine contribution. Emission spectra were recorded from 310 to 450 nm using excitation and emission slit widths of 7 nm and an integration time appropriate for the instrument sensitivity. Background fluorescence from RNA-containing buffer alone was measured separately and subtracted where necessary. All measurements were performed in at least three independent replicates, and data are reported as smoothed curve for the mean.

***Circular Dichroism***

The CD spectra were recorded using a Jasco J-815 spectrometer to capture the distinct profiles of both matched and mismatched dsRNA samples. Spectra of these dsRNA were collected at a concentration of 5 μM. Utilizing a cuvette with a 0.1 cm path length, the spectra were measured over a range of 190 nm to 320 nm. spectra were recorded at 20 °C. The CD spectra were at least collected in triplicates. To ensure precision, each spectrum represents an average of over 3 scans, with a scanning speed of 100 nm/min and molar ellipticity curve for each is represented.

***Biolayer Inferometry***

Biolayer interferometry was performed using the Gator Bio Basic instrument at 25°C. GST-fusion protein was immobilized onto anti-GST biosensors after hydration and baseline equilibration in kinetics buffer (PBS, 0.01% Tween-20, and 0.1% BSA). Sensors were exposed to matched or (n-1) MM dsRNA to monitor association, followed by transfer to buffer for dissociation analysis. Reference-subtracted sensorgrams were fitted using a 1:1 binding model with Gator Bio analysis software to to derive the association rate constant (k_on_), dissociation rate constant (k_off_), and equilibrium dissociation constant (K_d_). As we want to see the interaction stability, we calculated k_off_ which can be reported with confidence with one analyte concentration.

***Virtual screening for FDA-approved drugs***

A library of ~5000 FDA approved drugs were screened for the binding ability at the active site and ZnF1 motif of SARS-CoV2 NSP14. The NSP14 structure was pre-processed, polar hydrogen bonds added, kollman charges added and pdbqt structure was generated using Autodocktools. Grid box was defined for the binding regions using Autodocktools. The drug library was energy minimized and converted to pdbqt format using openbabel. Autodock Vina was used to do the virtual screening(*59*).

***Biochemical validation of the selected drugs***

The drugs identified from virtual screening were first checked for their potential to inhibit NSP14 exonuclease activity biochemically. The drugs were added to the fluorescence-based exonuclease assay setup at a concentration of 50μM and the initial enzyme velocities were calculated. Selected inhibitors from the assay were serial diluted in the indicated range. The fluorescence of each dilution was measured in the linear activity range and used to determine the IC_50_ for selected compounds using the three-parameter non-linear regression function of GraphPad Prism (9.1.2).

***Sulforhodamine B (SRB) assay***

Sulforhodamine B (SRB) assay was used for cytotoxic profiling of zinc undecylenate (ZU), pyridinium phosphate (PP), zinc chloride, sodium chloride and remdesivir (RDV). Vero E6 cells were seeded into 96-well plate with $5\times{10}^{3}$ cells/well and allowed to adhere for 24 hours. Next day, cells were treated with the varying concentrations (1µM to 100µM) of above drugs for an additional 24 hours. Post treatment, the cells were fixed with ice-cold 10% trichloroacetic acid (TCA) for 1 hour at 4°C, followed by four washes with deionized water. The fixed biomass was stained with 0.4% SRB (w/v) in 1% acetic acid for 30 min at room temperature. Subsequently, washed 4 times with 1% acetic acid to remove the unbound dye. Subsequently, 10 mM Tris-base (pH 10.5) was added to solubilize protein-bound SRB at 37$℃$ and the absorbance was measured at 564 nm using a VANTAstar multi-well plate reader (BMG LABTECH). Data were normalized against untreated controls to determine relative cell viability.

***SARS-CoV-2 whole-genome sequencing and data analysis***

Genome sequencing was done using Oxford Nanopore Technology^6^. The ONT library preparation protocol- PCR tiling of SARS-CoV-2 virus with Rapid barcoding (Version: PCTR_9125_v110_revB_24Mar2021) was used for sequencing on ONT platform. In brief, 50 ng of total RNA was taken to synthesize single-stranded cDNA using LunaScript RT SuperMix (New England Biolabs), followed by viral genome amplification using SARS-CoV-2 specific primer pools (IDT). Further, the amplicons were pooled and ligated with rapid barcode sequences (SQK-RBK110.96) followed by SPRI bead purification. The purified library was ligated with adapter protein and loaded on the MinION Mk1B/Mk1C platform from Nanopore. The extracted RNA was utilized to synthesize cDNA and the viral genome was further amplified using two separate PCR reactions. The pooled amplicons then underwent tagmentation to tag adapters followed by the post-tagmentation clean-up and a second round of PCR amplification, ligating index adapters. The indexed amplicons were pooled, purified, and then quantified using Qubit dsDNA HS Assay kit (Thermo Fisher Scientific). A loading concentration of 11 pM was prepared by denaturing and diluting the libraries in accordance with the MiSeq System Denature. Sequencing was performed on the MiSeq system, using the MiSeq Reagent Kit v3 (150 cycles) at 2×75 bps read length.

For data analysis, the raw fast5 files from ONT MinION were base called and demultiplexed using Guppy basecaller that uses the base calling algorithms of Oxford Nanopore Technologies (Nanopore Community) with phred quality cut-off score >7 on GPU-linux accelerated computing machine. Reads with a Phred quality score of less than 7 were discarded to filter the low-quality reads. The resultant demultiplexed fastq were normalised by a read length of 1200 bps (approximate size of amplicons) for further downstream analysis and aligned to the SARS-CoV-2 reference (MN908947.3) using the aligner Minimap2 v2.17^7^. Nanopolish were used to index raw fast5 files for variant calling from the minimap output files. To create consensus fasta, bcftools v1.8 was used with normalised minimap2 output. Two independent methods are used for variant calling from the high-quality reads to detect low frequency somatic variants with high confidence and minimal sequencing platform artifacts/error. The analysis protocol and pipeline for the detection of Low-Frequency Mutations (Quasispecies Diversity) in RNA Viral Genome Sequencing Data is published for the scientific community in protocols.io ([**https://dx.doi.org/10.17504/protocols.io.n92ld4e18l5b/v1**](https://dx.doi.org/10.17504/protocols.io.n92ld4e18l5b/v1))^8^. This extensive protocol significantly reduces the false variants detected at low frequencies. The Confidence Criteria used to classify the mutations are as follows: - Lineage Mutations - Viral stock Consensus Variation, Depth > 400, ALT_Allele Frequency > 0.9: High confidence - Depth > 400, ALT_Allele > 10 reads, ALT_Allele reads mapped through both strands: Moderate confidence - Depth > 400, ALT_Allele > 10 reads, ALT_Allele reads mapped through both strands but No treatment control also has reads mapped (<10 reads): Low confidence - Depth > 400, ALT_Alleles mapping to only one strand.

**References:**

1.	Katoh, K., Misawa, K., Kuma, K. & Miyata, T. MAFFT: a novel method for rapid multiple sequence alignment based on fast Fourier transform. *Nucleic acids research* **30**, 3059–3066 (2002).

2.	Cole, C., Barber, J. D. & Barton, G. J. The Jpred 3 secondary structure prediction server. *Nucleic acids research* **36**, W197–W201 (2008).

3.	Jumper, J. *et al.* Highly accurate protein structure prediction with AlphaFold. *nature* **596**, 583–589 (2021).

4.	Pettersen, E. F. *et al.* UCSF Chimera—a visualization system for exploratory research and analysis. *Journal of computational chemistry* **25**, 1605–1612 (2004).

5.	Trott, O. & Olson, A. J. AutoDock Vina: improving the speed and accuracy of docking with a new scoring function, efficient optimization, and multithreading. *Journal of computational chemistry* **31**, 455–461 (2010).

6.	Jain, M., Olsen, H. E., Paten, B. & Akeson, M. The Oxford Nanopore MinION: delivery of nanopore sequencing to the genomics community. *Genome biology* **17**, 239 (2016).

7.	Li, H. Minimap2: pairwise alignment for nucleotide sequences. *Bioinformatics* **34**, 3094–3100 (2018).

8.	Aswin, K. & Natarajan, V. T. Detection of Low-Frequency Mutations (Quasispecies Diversity) in RNA Viral Genome Sequencing Data. *protocols.io* https://doi.org/dx.doi.org/10.17504/protocols.io.n92ld4e18l5b/v1 (2026) doi:dx.doi.org/10.17504/protocols.io.n92ld4e18l5b/v1.
